# Peroxiredoxin 1 sustains selenoprotein synthesis to promote cellular resistance to copper stress

**DOI:** 10.64898/2026.12.15.774322

**Authors:** Yu-Xuan Chang, Frederick S. Yen, Nora T. Kiledjian, Alyssa B. Monteleone-Haught, Ryan W. Martin, Edward J. Hartsough, Chang Jiang, Crystal S. Conn, Kivanç Birsoy, Donita C. Brady

## Abstract

Copper (Cu) is an essential transition metal whose redox properties support diverse cellular processes, yet the mechanisms that enable cells to adapt to elevated Cu availability remain poorly defined. Here, we identify a previously unappreciated role for peroxiredoxin 1 (PRDX1) in maintaining selenoprotein synthesis during Cu stress. Using a metabolism-focused CRISPR-Cas9 screen, we identified selenoprotein synthesis as a determinant of cellular resistance to Cu stress. We find that Cu impairs selenoprotein synthesis at the level of UGA recoding and that PRDX1 is required to maintain selenoprotein expression under these conditions. Supplementation with selenium (Se) mitigated the Cu sensitivity of PRDX1-deficient cells without reducing intracellular Cu accumulation, linking the capacity for selenoprotein synthesis to cellular resistance to Cu. Mechanistically, our findings implicate the thioredoxin reductase–thioredoxin–PRDX1 redox axis in coupling hydrogen peroxide homeostasis to the translational regulation of selenoprotein expression. Cu-induced nuclear accumulation of the redox-sensitive selenocysteine insertion sequence (SECIS)-binding protein 2 (SBP2) was accompanied by altered ribosomal engagement of the selenoprotein translation machinery, whereas loss of PRDX1 compromised SBP2 abundance during Cu stress. Together, these findings identify PRDX1 as a regulator of selenoprotein synthesis and reveal a previously unrecognized link between Cu homeostasis, Se metabolism, and redox-dependent translational control.

**Highlights:**

1. Selenoprotein synthesis supports cellular resistance to copper stress.
2. Copper impairs selenoprotein synthesis through reduced UGA recoding.
3. PRDX1 maintains selenoprotein expression during copper stress.
4. Hydrogen peroxide contributes to copper-induced selenoprotein suppression.
5. PRDX1 preserves SBP2 abundance during copper stress.

## 1. Introduction

Copper (Cu) is an essential transition metal whose redox properties support the activity of enzymes involved in mitochondrial respiration, antioxidant defense, and cellular metabolism[1]. Beyond these canonical functions, emerging evidence indicates that Cu serves as a dynamic regulator of signaling and metabolic pathways through interactions with protein targets[2–4], expanding its role beyond that of a static catalytic or structural cofactor. Given that Cu cannot be synthesized or degraded, cells rely on tightly coordinated mechanisms to maintain sufficient Cu availability to support physiological functions while limiting its toxicity[5]. The importance of maintaining Cu homeostasis is underscored by the pathological consequences of Cu deficiency in Menkes disease[6] and Cu accumulation in Wilson disease[7,8]. At the cellular level, excessive Cu accumulation has been implicated in multiple forms of regulated cell death, including apoptosis[9–11], ferroptosis[12,13], pyroptosis[14], and the more recently described process of cuproptosis[15]. While considerable efforts have been directed toward defining the molecular mechanisms of Cu-induced cell death, less is known about the cellular processes that enable adaptation to elevated Cu availability and limit its toxicity.

The ability of cells to maintain redox homeostasis relies, in part, on the availability of selenium (Se), an essential micronutrient incorporated into a subset of proteins as the amino acid selenocysteine (Sec)[16]. The human proteome contains 25 selenoproteins, several of which, including glutathione peroxidases and thioredoxin reductases, play central roles in regulating cellular redox balance and susceptibility to oxidative stress[17,18]. The importance of selenoproteins in maintaining cellular fitness is exemplified by the requirement for glutathione peroxidase 4 (GPX4) in limiting lipid peroxidation and ferroptotic cell death[19,20]. Interestingly, Cu overload has been associated with alterations in cellular Se content, selenoprotein abundance, and selenoprotein P (SELENOP) secretion, suggesting a functional interplay between Cu and Se metabolism[21,22]. However, the molecular basis for this relationship and the contribution of selenoprotein synthesis to cellular adaptation to Cu stress remain poorly defined.

Unlike the incorporation of canonical amino acids into proteins, Sec incorporation requires specialized biosynthetic and translational machinery[23]. Organic and inorganic sources of Se are metabolized through distinct pathways that converge on a common intermediate, selenide. Whereas inorganic Se is reduced through the thioredoxin and glutathione systems, selenocysteine lyase (SCLY) contributes to the utilization of organic Se. Selenide is subsequently converted by selenophosphate synthetase 2 (SEPHS2) to selenophosphate, which serves as the Se donor for the generation of Sec-tRNA by selenocysteine synthase (SEPSECS). Incorporation of Sec into nascent polypeptides occurs through the recoding of in-frame UGA stop codons and requires a selenocysteine insertion sequence (SECIS), SECIS-binding protein 2 (SBP2), and the Sec-specific elongation factor EEFSEC[24]. The complexity of this biosynthetic pathway provides multiple opportunities for regulating selenoprotein expression in response to changes in nutrient availability and cellular redox state[25,26]. Given the role of selenoproteins in maintaining redox homeostasis, mechanisms that couple their synthesis to changes in intracellular redox signaling may be particularly important for cellular adaptation to metabolic stress.

Peroxiredoxins (PRDXs) are a family of cysteine-dependent peroxidases that contribute to both hydrogen peroxide (H₂O₂) detoxification[27,28] and redox-dependent signal transduction[29–32]. The catalytic activity of typical 2-Cys peroxiredoxins, including PRDX1, is maintained through the NADPH-dependent thioredoxin reductase–thioredoxin redox system. Beyond their established functions in peroxide metabolism, emerging evidence implicates peroxiredoxins in the regulation of selenoprotein synthesis. Specifically, PRDX6 facilitates Se utilization through the formation of a transient sulfur–selenium intermediate at its catalytic cysteine, enabling Se delivery to SEPHS2 and thereby supporting GPX4 expression and resistance to ferroptosis[33–35]. These findings establish a function for peroxiredoxins in selenoprotein synthesis beyond their canonical peroxidase activity. Whether other members of the peroxiredoxin family contribute to the regulation of selenoprotein synthesis, particularly in response to perturbations in metal homeostasis and cellular redox balance, remains unclear.

Here, we identify a functional relationship between Cu homeostasis and selenoprotein synthesis that contributes to cellular resistance to Cu stress. Through a metabolism-focused CRISPR-Cas9 screen, we uncovered a previously unappreciated role for PRDX1 in maintaining the cellular capacity for selenoprotein synthesis. Our findings suggest that, distinct from the role of PRDX6 in facilitating Se utilization, PRDX1 contributes to selenoprotein expression through redox-dependent regulation of the machinery required for Sec incorporation. These findings expand the biological functions of peroxiredoxins and provide a molecular basis for understanding how perturbations in Cu homeostasis influence Se metabolism and cellular redox adaptation.

## 2. Materials and methods

### 2.1. Cell culture

Human embryonic kidney HEK293T cells (ATCC, Cat. No. CRL-3216) were maintained in RPMI 1640 medium supplemented with 10% (v/v) fetal bovine serum (FBS) and 1% (v/v) penicillin-streptomycin (P/S), hereafter referred to as complete growth medium. Cells were cultured at 37°C in a humidified atmosphere containing 5% CO_2_ and routinely passaged using trypsin-EDTA upon reaching 80-90% confluency. All genetically modified HEK293T cell lines were maintained under the same culture conditions unless otherwise indicated.

### 2.2. Reagents and antibodies

RPMI 1640 medium (Cat. No. 11875-085), penicillin-streptomycin (P/S; Cat. No. 15140-122), Opti-MEM (Cat. No. 31985-070), trypsin-EDTA (Cat. No. 25300-054) and Hanks’ balanced salt solution (HBSS, Cat. No. 14175-079) were purchased from Gibco. Fetal bovine serum (FBS, Cat. No. 12306C), Copper(II) chloride (CuCl_2_, Cat. No. C3279), sodium selenite (Cat. No. 214485), hydrogen peroxide (H_2_O_2_, Cat. No. H1009), catalase (Cat. No. C9322), N-ethylmaleimide (NEM, Cat. No. E3876), Halt^TM^ protease and phosphatase inhibitor cocktail (Cat. No. 78445), β-mercaptoethanol (BME, Cat. No. M6250), poly-L-lysine solution (Cat. No. P4707), magnesium chloride (MgCl_2_, Cat. No. M9272), Trizma base (Tris-Base, Cat. No. T6066), X-tremeGENE HP DNA transfection reagent (Cat. No. 06366546001), Hoechst 33258 (Cat. No. H21491), cycloheximide (CHX, Cat. No. 01810), diethyl pyrocarbonate (DEPC, Cat. No. D5758) and nitric acid (HNO_3_, 67-70%, Cat. No. NX0407-1) were purchased from Sigma-Aldrich. Selenomethionine (Cat. No. AA0037Z9) was purchased from AA Blocks. Auranofin (Cat. No. 15316) was purchased from Cayman Chemical Company. TRi-1 (Cat. No. HY-125006), PX-12 (Cat. No. HY-13734), elesclomol (Cat. No. HY-12040) and hygromycin B (Cat. No. HY-B0490) were purchased from MedChem Express. Polybrene (Cat. No. sc-134220) was purchased from Santa Cruz Biotechnology. Blasticidin (Cat. No. A11139-03) was ordered from Invitrogen. Bovine serum albumin (BSA, Cat. No. 700-100P) was purchased from GeminiBio. Non-fat dry milk (Cat. No. M0841) was purchased from LabScientific, Laemmli sample buffer was purchased from Bio-Rad. Prolong diamond antifade (Cat. No. P36965), methanol (Cat. No. BP11054), NP-40 Surfact-Amps™ Detergent Solution (Cat. No. 85124), sodium chloride (NaCl, Cat. No. BP358-10), Tween 20 (Cat. No. BP337-500), puromycin (Cat. No. A11138-03), Trypan Blue Stain (0.4%, Cat. No. T10282), potassium chloride (KCl, Cat. No. AM9640G), dithiothreitol (DTT, Cat. No. BP1725) and HEPES (Cat. No. BP310-5) were purchased from Thermo Scientific. Goat serum (Cat. No. S26) was purchased from EMD Millipore. Tris-HCl (Cat. No. IB70162) was purchased from IBI Scientific. PBS Buffer Powder (Cat. No. EB1200) was purchased from Accuris Instruments. Ex Taq DNA Polymerase (Cat. No. RR001B) was purchased from Takara. 10 ppm ICP Mix Standard 4 (Cat. No. CMS-4), 10 ppm ICP Mix Standard 5 (Cat. No. CMS-5) and 10 ppm Fluoride Stable Elements ICP Standard (Cat. No. CMS-3) were purchased from Inorganic Ventures.

Primary and secondary antibodies used for immunoblotting and immunofluorescence are listed in Tables 1 and 2, respectively. For immunoblotting, antibodies were diluted in Tris-buffered saline containing Tween 20 (TBST) supplemented with either 5% (w/v) non-fat milk or 5% (w/v) BSA, as indicated in Table 1. For immunofluorescence, antibodies were diluted in phosphate-buffered saline (PBS) supplemented with 1% (w/v) BSA.

**Table 1.**
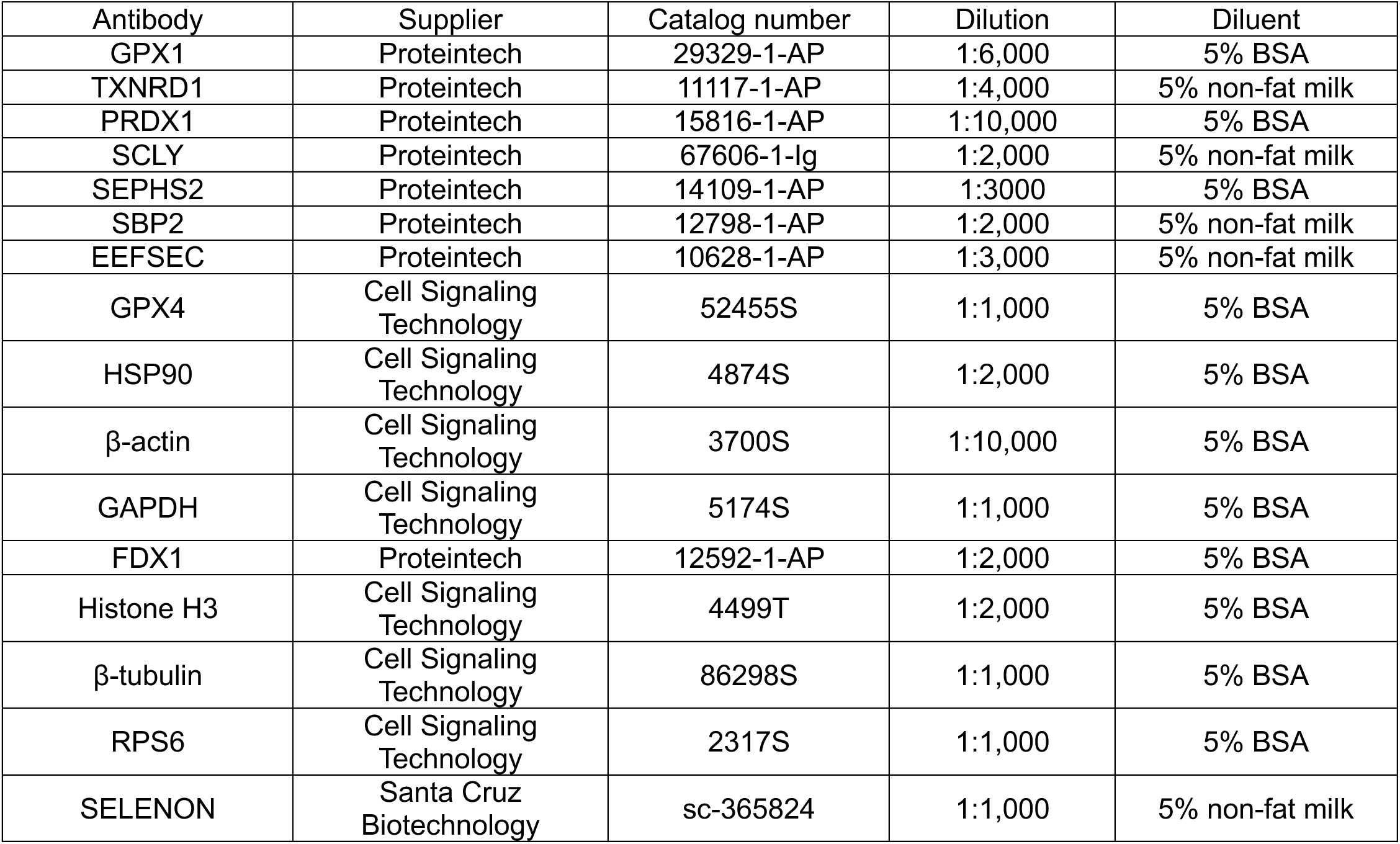
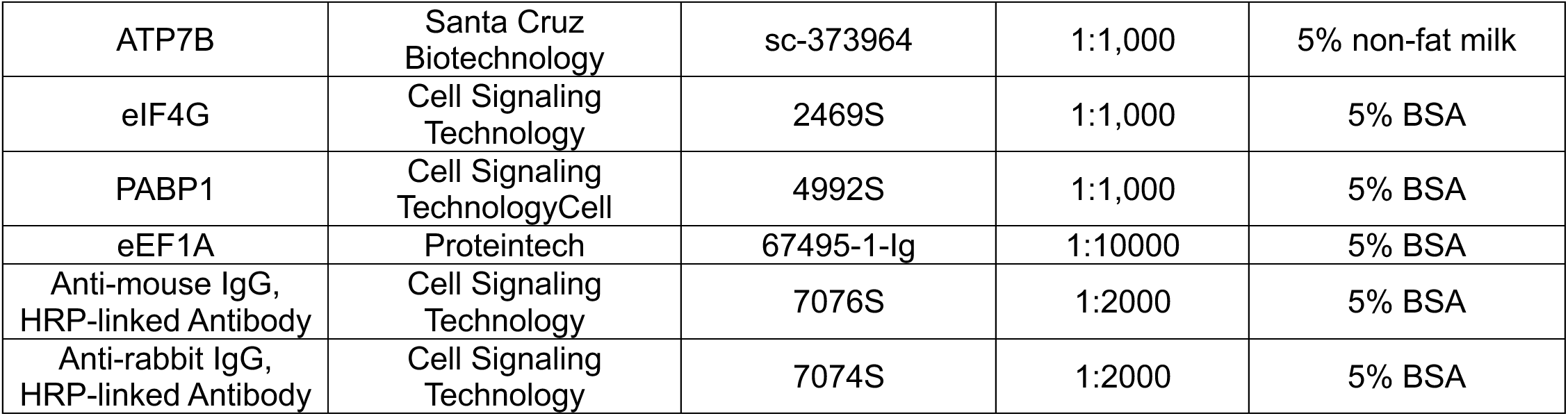
Antibodies for immunoblotting used in this study.

**Table 2.** Antibodies for immunofluorescence used in this study.

| Antibody | Supplier | Catalog number | Dilution | Diluent |
|---|---|---|---|---|
| PRDX1 | Proteintech | 66820-1-Ig | 1:400 | 1% BSA |
| SBP2 | Proteintech | 12798-1-AP | 1:400 | 1% BSA |
| Alexa Fluor 488 goat anti-mouse IgG | Invitrogen | A11001 | 1:2000 | 1% BSA |
| Alexa Fluor 680 goat anti-rabbit IgG | Invitrogen | A21109 | 1:2000 | 1% BSA |

### 2.3. Plasmids and molecular cloning

pLentiCRISPRv2-puro (Addgene plasmid #52961) was used to create pLentiCRISPRv2-puro-GFP Control-sgRNA (5’-CACCGTCGTGCGCTTCCGGCGGTA) pLentiCRISPRv2-puro-*FDX1*-sgRNA (human *FDX1* target sequence 5’-GCCGCTTCTGCTGTCCTCGG), pLentiCRISPRv2-puro-*SCLY*-sgRNA (human *SCLY* target sequence 5’-GAAGCAGCGCGTGGATGTGG), pLentiCRISPRv2-puro-*SEPHS2*-sgRNA (human *SEPHS2* target sequence 5’-AACCCTTGGATTATAATCGG), pLentiCRISPRv2-puro-*ATP7B*-sgRNA (human *ATP7B* target sequence 5’-GATAAGTGATGACGGCCTCT), pLentiCRISPRv2-puro-*PRDX1*-sgRNA (human *PRDX1* target sequence 5′-TCTCGTTCAGGTATGTCATC). pLX303-RFP and pLX303-PRDX1-WT-HA was created by cloning the RFP cDNA sequence or human PRDX1 cDNA sequence with an C terminus HA tag into the pLX303 (Addgene plasmid #25897). The firefly luciferase-based Sec incorporation reporter constructs were generated by Monteleone-Haught *et* al. (in revision), herein referred to as Luc_WT_-SECIS or Luc_Mut_-SECIS reporter. The LucMut-SECIS construct was subsequently modified in this study by replacing the puromycin resistance cassette with a blasticidin resistance cassette. pLX313-Renilla luciferase (plasmid #118016) and pCS2 + HyPer7 (plasmid #136466) were purchased from Addgene and used as it is. pLX303-PRDX1-C52A-HA, pLX303-PRDX1-C71A-HA, pLX303-PRDX1-C83A-HA, pLX303-PRDX1-C173A-HA were created by site-directed mutagenesis of the pLX303-PRDX1-WT-HA plasmid to change Cysteine52, Cysteine71, Cysteine83, Cysteine173 to Alanine, respectively. pLX303-PRDX1-C52A/C173A-HA was created by site-directed mutagenesis of the pLX303-PRDX1-C52A-HA plasmid to change the Cysteine173 to Alanine.

### 2.4. Lentivirus production and transduction

Lentiviruses were generated in HEK293T cells using a second-generation lentiviral packaging system. Briefly, HEK293T cells were seeded at a density of 1 × 10⁶ cells per 6-cm dish in 3 mL of complete growth medium. The following day, upon reaching approximately 70% confluency, the medium was replaced with 3 mL of RPMI 1640 medium supplemented with 10% (v/v) FBS without P/S. Cells were transfected with the lentiviral transfer plasmid, psPAX2 packaging plasmid, and pMD2.G envelope plasmid at a molar ratio of 1:1:1, with a total of 2 µg of plasmid DNA, using 6 µL of X-tremeGENE HP DNA transfection reagent. The plasmid DNA and transfection reagent were separately diluted in Opti-MEM, combined in a final volume of 100 µL, and incubated at room temperature for 20 min before being added dropwise to the cells. Following overnight incubation (∼16 h), the medium was replaced with complete growth medium. Lentivirus-containing supernatants were collected 24 h later and centrifuged at 1,500 rpm for 5 min to remove cellular debris. The resulting supernatants were aliquoted and stored at -80°C until use.

For lentiviral transduction, cells were seeded at a density of 1 × 10⁶ cells per 6-cm dish in 3 mL of complete growth medium. The following day, upon reaching approximately 70% confluency, the medium was replaced with fresh medium containing lentiviral supernatant and 8 µg/mL polybrene. Following overnight incubation (∼16 h), the medium was replaced with complete growth medium. On the following day, cells were passaged into new culture dishes containing complete growth medium supplemented with the appropriate selection antibiotic. Antibiotic concentrations were empirically determined using kill curves in parental cells prior to transduction. The lowest antibiotic concentration sufficient to eliminate all untransduced cells was used for selection.

### 2.5. Generation of CRISPR-Cas9 knockout and stable protein-expressing cell lines

To generate *GFP* control and *ATP7B*, *SCLY*, *SEPHS2*, *PRDX1*, and *FDX1* knockout (KO) cell lines, HEK293T cells were transduced with lentiviruses generated from the corresponding lentiCRISPR v2 constructs described in Section 2.3 and subjected to puromycin selection. Single-cell-derived *ATP7B*, *SCLY*, *SEPHS2*, and *PRDX1* KO clones were subsequently isolated by limiting dilution. Briefly, cells were diluted in complete growth medium to a density of 0.8 cells per 100 µL and seeded in 96-well plates at a volume of 100 µL per well. Individual clones were subsequently expanded. Depletion of the corresponding target proteins was confirmed by immunoblotting as described in Section 2.10.

To generate *PRDX1* KO cells stably expressing RFP, HA-tagged wild-type PRDX1 (PRDX1-WT), or HA-tagged PRDX1 cysteine mutants (C52A, C71A, C83A, C173A, and C52A/C173A), *PRDX1* KO cells were transduced with lentiviruses generated from the corresponding pLX_303 constructs and subjected to blasticidin selection. Expression of PRDX1 in PRDX1 KO cells was confirmed by immunoblotting as described in Section 2.10.

To established cell lines stably co-expressing either reporter and Renilla luciferase, *GFP* control, *SCLY* KO, and *PRDX1* KO cells were co-transduced with lentiviruses generated from the corresponding pLV[Exp]-Blasti-CMV and pLX_313 constructs and subjected to blasticidin and hygromycin selection.

All lentivirus production and transduction procedures were performed as described in Section 2.4.

### 2.6. Cell proliferation and doubling time

HEK293T cells were seeded in 96-well plates at a density of 500 cells per well in 200 µL of complete growth medium containing the indicated treatments, with three replicate wells per condition. On the day of seeding (day 0) and after 5 days of growth (day 5), cell viability was assessed using the CellTiter-Glo^®^ Luminescent Cell Viability Assay (Promega, Cat. No. G7573). Briefly, 50 µL of CellTiter-Glo reagent was added to each well, and luminescence was measured using a SpectraMax M3 microplate reader (Molecular Devices). The number of population doublings was estimated by calculating the log_2_ fold change in luminescence on day 5 relative to day 0.

### 2.7. Inductively coupled plasma mass spectrometry (ICP-MS)

Cells were seeded in 10-cm dishes at a density of 2.5 × 10⁵ cells per dish. At 6 h post-seeding, cells were supplemented with 10 nM sodium selenite or selenomethionine (SeMet), followed by treatment with 50 µM CuCl_2_ the following morning. Cells were incubated for an additional 48 h before sample collection. At least three biological replicates were prepared for each condition. Prior to sample collection, all microcentrifuge tubes were prewashed with 4% HNO_3_, thoroughly rinsed with ultrapure water, and air-dried to minimize trace metal contamination. Cells were washed twice with PBS and incubated with trypsin-EDTA for 2 min at room temperature. Cells were collected in 1 mL of PBS and centrifuged at 270 × g for 3 min. Following removal of the supernatant, cell pellets were resuspended in 1 mL of PBS. A 15 µL aliquot of each cell suspension was mixed with an equal volume of trypan blue for cell counting. Cell counts were determined in duplicate, and the mean was recorded for subsequent normalization. The remaining cell suspension was centrifuged at maximum speed for 1 min, and the supernatant was carefully removed. Cell pellets were digested overnight in 50 µL of concentrated trace-metal-grade HNO_3_. Subsequently, 1,200 µL of ultrapure water and 50 µL of hydrogen peroxide (H_2_O_2_) were added, resulting in a final dilution factor of 26. Samples were vortexed and centrifuged at maximum speed for 10 min to remove insoluble debris.

Elemental concentrations in the resulting supernatants were determined using an iCAP TQ ICP-MS instrument (Thermo Fisher Scientific) operated in helium kinetic energy discrimination (KED) mode to minimize polyatomic interferences. Calibration standards containing 0, 10, 100, 500, and 1,000 ppb of the indicated analytes were prepared by diluting CMS-4 and CMS-5 multielement stock solutions in 4% HNO_3_ prepared with ultrapure water. A 100 ppb germanium-73 solution was used as an internal standard.

### 2.8. Metabolism-focused CRISPR-Cas9 screening and pathway enrichment analysis

Metabolism-focused Cas9/sgRNA libraries were designed, and genetic screens were performed and analyzed as previously described[36,37]. Briefly, 30 million HEK293T cells were infected with a lentiviral Cas9/sgRNA library at a multiplicity of infection (MOI) of 0.7. At 48 h post-infection, cells were selected with puromycin for 72 h and allowed to recover for 24 h. Thirty million cells were pelleted and frozen as the initial sample, and the remaining cells were seeded into ten 15-cm dishes at a density of 3 million cells per dish. Cells were passaged every 3 days and maintained under the indicated treatment conditions for approximately 14 population doublings. Following 14 doublings, 30 million cells were harvested for genomic DNA (gDNA) extraction using the QIAamp Blood Midi Kit (spin protocol, QIAGEN, Cat. No. 51185). sgRNAs were PCR-amplified from 30 µg of gDNA using Ex Taq DNA Polymerase, gel-purified, and sequenced on a NextSeq 500 (Illumina) to quantify sgRNA abundance. Following sequencing read mapping, sgRNA counts were determined, and guide scores were calculated as the log_2_ fold change in normalized sgRNA read counts between the final and initial samples. Gene scores were defined as the median of the corresponding guide scores, and differential gene scores were calculated by subtracting the gene score in vehicle-treated cells from that in Cu-treated cells. The CRISPR-Cas9 screening data, including sgRNA sequencing read counts, individual sgRNA scores, and gene-level scores, are provided in the Supplementary Materials (Supplementary File 1).

For pathway enrichment analysis, the top 25 genes whose depletion sensitized cells to Cu treatment were selected based on their differential gene scores and subjected to Reactome pathway overrepresentation analysis using g:Profiler. The 2,996 genes included in the metabolism-focused CRISPR screen were used as the custom background gene set. Statistical significance of pathway enrichment was determined using a cumulative hypergeometric test followed by correction for multiple comparisons. Fold enrichment was calculated as the ratio of the observed to the expected number of input genes associated with each pathway. The R script used for pathway enrichment analysis and visualization is provided in the Supplementary Materials (Supplementary File 2).

### 2.9. Immunoblotting

Cells of the indicated genotypes were subjected to the indicated treatments, washed with ice-cold phosphate-buffered saline (PBS), and lysed in ice-cold RIPA buffer supplemented with 1× Halt™ Protease and Phosphatase Inhibitor Cocktail. Cell lysates were cleared by centrifugation at 12,000 × g for 5 min at 4°C, and protein concentrations were determined using the BCA Protein Assay (Thermo Scientific, Cat. No. 23227) with BSA as the standard. Unless otherwise indicated, protein samples were prepared in reducing Laemmli sample buffer containing BME and boiled prior to SDS-PAGE. Equal amounts of protein were resolved by SDS-PAGE and transferred onto nitrocellulose membranes using a Trans-Blot^®^ Turbo™ Transfer System (Bio-Rad). Proteins were detected by immunoblotting using the appropriate primary and secondary antibodies listed in Table 1.

### 2.10. Cell viability and Cu sensitivity assays

To assess cellular resistance to Cu-induced cytotoxicity, cells were seeded in 96-well plates at a density of 500 cells per well in 100 µL of complete growth medium, with six replicate wells per condition. At 6 h post-seeding, 100 µL of medium containing CuCl_2_ at twice the desired final concentrations was added to each well, resulting in a final culture volume of 200 µL per well. Following 5 d of Cu exposure, cell viability was assessed using the CellTiter-Glo^®^ Luminescent Cell Viability Assay according to a modified manufacturer’s protocol. Briefly, 30 µL of CellTiter-Glo^®^ reagent was added directly to each well without removing the culture medium, and the plates were shaken on a rocker for 2 min to facilitate cell lysis. The plates were subsequently incubated at room temperature for 10 min to stabilize the luminescent signal. Luminescence was measured using a Spark^®^ multimode microplate reader (Tecan) with an integration time of 1,000 ms.

### 2.11. UGA recoding reporter assay

Cells stably co-expressing either the Luc_WT_-SECIS or Luc_Mut_-SECIS reporter and Renilla luciferase were seeded in triplicate in 6-cm dishes at a density of 6 × 10⁴ cells per dish and subjected to the indicated treatments. Firefly and Renilla luciferase activities were measured using the Dual-Luciferase^®^ Reporter Assay System (Promega, Cat. No. E1980) according to the manufacturer’s instructions. Briefly, cells were washed with 1 mL of ice-cold PBS and lysed directly in the culture dishes. Cell lysates were subjected to two freeze-thaw cycles to facilitate complete cell lysis. Subsequently, 20 µL of each lysate was used to measure firefly and Renilla luciferase activities on a Spark^®^ multimode microplate reader (Tecan) with an integration time of 5,000 ms. Each sample was measured in technical duplicate, and the mean of the two measurements was used for subsequent analysis. Firefly luciferase activity was normalized to the corresponding Renilla luciferase activity to determine relative UGA recoding efficiency.

### 2.12. Selenium supplementation

To assess the protective effects of Se against Cu-induced cytotoxicity in *GFP* control and KO cells, cells were seeded in 96-well plates at a density of 250 cells per well in 100 µL of complete growth medium, with six replicate wells per condition. At 6 h post-seeding, cells were supplemented with 50 µL of medium containing sodium selenite or SeMet at four times the desired final concentrations. The following morning, 50 µL of medium containing CuCl₂ at four times the desired final concentrations was added to each well, resulting in a final culture volume of 200 µL per well. Following 5 d of Cu exposure, cell viability was assessed using the CellTiter-Glo® Luminescent Cell Viability Assay as described in Section 2.11. Luminescence was measured using a Spark® multimode microplate reader (Tecan) with an integration time of 1,000 ms.

### 2.13. RNA sequencing and transcriptomic analysis

Following the indicated treatments, total RNA was extracted from HEK293T cells using the RNeasy Plus Mini Kit (QIAGEN, Cat. No. 74134) according to the manufacturer’s instructions. Poly(A) mRNA was enriched from total RNA using the NEBNext® Poly(A) mRNA Magnetic Isolation Module (New England Biolabs, Cat. No. E7490L). Strand-specific RNA sequencing libraries were subsequently prepared using the NEBNext® Ultra™ II Directional RNA Library Prep Kit for Illumina® (New England Biolabs, Cat. No. E7760L) according to the manufacturer’s instructions. Libraries were purified using AMPure XP magnetic beads (Beckman Coulter, Cat. No. A63881) and sequenced on an Illumina NextSeq 2000 sequencing platform using the NextSeq 1000/2000 P2 XLEAP-SBS Reagent Kit (100 cycles; Illumina, Cat. No. 20100987) in a paired-end configuration (2 × 55 bp). Sequencing data were demultiplexed and converted to FASTQ files using Illumina BCL Convert (v4.0.0).

For RNA sequencing data analysis, transcript abundance was quantified from sequencing reads using Salmon[38] against the human reference transcriptome corresponding to the GRCh38 (hg38) genome assembly. Transcript-level abundance estimates were aggregated to the gene level using the tximport R package[39], with transcript-to-gene mapping generated from GENCODE release 44 annotations (GRCh38.p14). Gene expression analysis and count normalization were subsequently performed using DESeq2[40]. Gene expression data for selected selenoprotein genes and genes involved in selenoprotein synthesis were extracted from the resulting dataset to compare transcript abundance between GFP control and PRDX1 KO cells under vehicle- and Cu-treated conditions. The complete gene-level transcript abundance dataset, including Ensembl gene identifiers and abundance estimates for each biological replicate, is provided in the Supplementary Materials (Supplementary File 3).

### 2.14. Analysis of PRDX1 oxidation

To assess the oxidation state of PRDX1, cells were seeded in 10-cm dishes at a density of 2.5 × 10⁵ cells per dish and subjected to the indicated treatments. Following incubation, the culture medium was aspirated, and cells were immediately incubated with PBS containing 20 mM NEM for 10 min at room temperature to block free thiol groups and preserve the thiol oxidation state of PRDX1. Cells were subsequently harvested, washed with NEM-free PBS, and lysed in ice-cold RIPA buffer supplemented with 1x Halt™ protease and phosphatase inhibitor cocktail. Cell lysates were cleared by centrifugation at 12,000 × g for 5 min at 4°C, and protein concentrations were determined using the BCA Protein Assay with BSA as the standard. Protein samples were prepared in either non-reducing Laemmli sample buffer without BME or reducing Laemmli sample buffer containing BME. Samples prepared under reducing conditions were boiled prior to SDS-PAGE, whereas samples prepared under non-reducing conditions were not subjected to heat denaturation. Non-reducing samples were used to assess the formation of disulfide-linked PRDX1 dimers, whereas reducing samples were used to assess total PRDX1 protein levels.

### 2.15. HyPer7-based live-cell imaging

*GFP* control and *PRDX1* KO cells were seeded in poly-D-lysine-coated 35-mm glass-bottom dishes (Bellco Glass, Cat. No. 1943-10012A) at densities of 1 × 10⁵ and 3 × 10⁵ cells per dish, respectively. The following day, the culture medium was replaced with RPMI 1640 medium supplemented with 10% (v/v) FBS without P/S. Cells were transiently transfected with 0.75 µg of pCS2 + HyPer7 plasmid using 2.25 µL of X-tremeGENE HP DNA transfection reagent. The plasmid DNA and transfection reagent were separately diluted in Opti-MEM and combined in a final volume of 20 µL before being added to the cells. On the following day, cells were washed twice with 1 mL of prewarmed PBS, followed by the addition of 1.98 mL of HBSS supplemented with 20 mM HEPES (pH 7.4). Cells were equilibrated in a tissue culture incubator for 15 min, followed by an additional 15 min of equilibration in the temperature-controlled chamber of the confocal microscope. Subsequently, 20 µL of HBSS containing the indicated treatment at 100 times the desired final concentration was added to each dish. Live-cell imaging was performed using a STELLARIS 5 confocal microscope (Leica Microsystems) equipped with a 63× oil-immersion objective, with the chamber temperature maintained at 37°C throughout image acquisition. HyPer7 was sequentially excited at 405 and 488 nm, with fluorescence emission collected at 520 nm for both excitation channels. For vehicle and CuCl_2_ treatments, images were acquired at five fields of view per condition at 5-min intervals over a period of 4 h. For H_2_O_2_ treatment, images were acquired at five fields of view per condition at 30-s intervals over a period of 10 min.

For visualization of intracellular H_2_O_2_ dynamics, HyPer7 ratiometric images were generated using Fiji/ImageJ. Fluorescence images acquired at 405 and 488 nm excitation were independently corrected for background fluorescence and converted to 32-bit images. Ratiometric images were subsequently generated by pixel-wise division of the background-corrected fluorescence intensity of the 488 nm excitation channel by that of the corresponding 405 nm excitation channel using the Image Calculator function in Fiji/ImageJ. Background regions outside cell boundaries were masked to minimize artifacts arising from division by low fluorescence intensities. The resulting ratiometric images were pseudocolored using the Fire lookup table (LUT), with identical display ranges applied across experimental conditions and time points to facilitate direct comparison of HyPer7 oxidation.

For quantitative analysis, cell segmentation and single-cell tracking were performed using Fiji/ImageJ in combination with Cellpose-SAM and TrackMate. Fluorescence images acquired at 405 and 488 nm excitation were summed to generate composite images for cell segmentation using Cellpose-SAM, while the original fluorescence images were retained for subsequent quantification. The resulting segmentation masks were imported into TrackMate, and individual cells were tracked throughout the time-lapse imaging period using the overlap-based tracking algorithm. Only cells that could be continuously tracked throughout the entire imaging period without interruptions, track splitting, or merging were included in subsequent analyses. Mean fluorescence intensities within individual cell boundaries were measured for both excitation channels and corrected for background fluorescence using cell-free regions within the corresponding field of view. The HyPer7 fluorescence ratio was calculated by dividing the background-corrected mean fluorescence intensity obtained at 488 nm excitation by that obtained at 405 nm excitation (F_488_/F_405_). An increase in this ratio was indicative of increased H_2_O_2_-dependent oxidation of HyPer7. The script used for quantitative analysis and visualization of HyPer7 fluorescence ratios is provided in the Supplementary Materials (Supplementary File 4).

### 2.16. Immunofluorescence microscopy

Cells were seeded in 24-well plates containing poly-L-lysine-coated glass coverslips at a density of 1.5 × 10⁵ cells per well in 500 µL of complete growth medium and subjected to the indicated treatments. At the experimental endpoint, cells were washed once with 500 µL of ice-cold PBS and fixed with 500 µL of prechilled methanol at −20°C for 10 min. Following fixation, cells were washed three times with 500 µL of PBS and blocked with 5% (v/v) goat serum in PBS for 1 h at room temperature. Coverslips were subsequently transferred to a humidified chamber and incubated overnight at 4°C with primary antibodies against PRDX1 and SBP2, each diluted 1:400 in PBS containing 1% (w/v) BSA. The following day, coverslips were washed three times with PBS and incubated with Alexa Fluor™ 488-conjugated goat anti-mouse and Alexa Fluor™ 680-conjugated goat anti-rabbit secondary antibodies, each diluted 1:2,000 in PBS containing 1% (w/v) BSA, for 1.5 h at room temperature in a humidified chamber. Following three washes with PBS, nuclei were counterstained with Hoechst 33258 diluted 1:5,000 in PBS for 10 min at room temperature, protected from light. Coverslips were subsequently washed three times with PBS and mounted onto microscope slides using antifade mounting medium. Fluorescence images were acquired using a STELLARIS 5 confocal microscope (Leica Microsystems) equipped with a 63× oil-immersion objective. Identical image acquisition settings were maintained across experimental conditions for each fluorescence channel. Images were processed using Fiji/ImageJ, with identical display intensity ranges applied to the corresponding fluorescence channels across experimental conditions.

### 2.17. Subcellular fractionation

Cells were seeded in 10-cm dishes at a density of 2.5 × 10⁵ cells per dish and subjected to the indicated treatments. At the experimental endpoint, cells were washed with ice-cold PBS, harvested on ice, and resuspended in 1 mL of ice-cold PBS. The cell suspension was divided into two portions: 250 µL was used for whole-cell lysate (WCL) preparation, and the remaining 750 µL was used for subcellular fractionation. Both portions were centrifuged at 2,000 rpm for 3 min at 4°C to pellet the cells. For WCL preparation, the cell pellet was lysed directly in ice-cold RIPA buffer supplemented with 1× Halt™ Protease and Phosphatase Inhibitor Cocktail.

For subcellular fractionation, the cell pellet was resuspended in 350 µL of ice-cold hypotonic resuspension buffer (RSB; 10 mM NaCl, 1.5 mM MgCl₂, and 10 mM Tris-HCl, pH 7.5) supplemented with 0.2% (v/v) NP-40 and 1× Halt™ Protease and Phosphatase Inhibitor Cocktail. Following incubation on ice for 10 min, samples were centrifuged at 1,300 × g for 5 min at 4°C to separate the nuclear pellet from the non-nuclear supernatant. The nuclear pellet was washed with 1 mL of ice-cold RSB without NP-40 and centrifuged again at 1,300 × g for 5 min at 4°C. The resulting nuclear pellet was lysed in ice-cold RIPA buffer. The non-nuclear supernatant was subjected to an additional centrifugation at 1,300 × g for 5 min at 4°C to remove residual nuclei, and the resulting supernatant was collected as the cytosolic fraction. Whole-cell and nuclear lysates were cleared by centrifugation at 12,000 × g for 5 min at 4°C. Protein concentrations in whole-cell lysates, nuclear fractions, and cytosolic fractions were determined using the BCA Protein Assay with BSA as the standard. Samples were subsequently subjected to immunoblotting as described in Section 2.10.

### 2.18. Polysome profiling

Cells were seeded in 15-cm dishes at a density of 3 × 10⁶ cells per dish and subjected to the indicated treatments. Following treatment, cells were washed with PBS containing 67 µg/mL cycloheximide and harvested in polysome lysis buffer (2 mM DTT, 67 µg/mL CHX, 1% Triton X-100, 10 mM HEPES, 100 mM KCl, and 5 mM MgCl_2_, prepared in DEPC-treated water, adjusted to pH 7.4, and sterile-filtered). Cell lysates were incubated on ice for 30 min with occasional vortexing and subsequently centrifuged at 12,500 rpm for 10 min. The resulting supernatants were collected, and protein concentrations were determined using a Bradford protein assay (Bio-Rad, Cat. No. 5000006). Approximately equal amounts of total protein from each sample were loaded onto 15-45% (w/v) sucrose gradients. Sucrose gradients were prepared by layering 6 mL of 15% sucrose over 6 mL of 45% sucrose, followed by mixing using a Gradient Master (BioComp) with the following settings: short sucrose, 15-45%, w/v, SW41, time of 1 min 53 s, angle of 81.5°, and speed of 17. The loaded sucrose gradients were ultracentrifuged at 37,000 rpm for 2 h at 4°C using an SW 41 Ti swinging-bucket rotor. Polysome profiles were generated by monitoring absorbance across the sucrose gradients using a Gilson-equipped Piston Gradient Fractionator and TRIAX software (BioComp). Fractions were collected for subsequent analysis. Polysome-to-monosome (P/M) ratios were calculated by dividing the area under the polysome peaks by the area under the monosome peak, using the lowest point of the profile as the baseline. Statistical significance was determined using an unpaired Student’s t-test.

### 2.19. Quantification and statistical analysis

Statistical analyses were performed using GraphPad Prism. Comparisons between two independent groups were performed using unpaired two-tailed Student’s or Welch’s *t*-tests, as appropriate. Comparisons among multiple groups involving one or two independent factors were performed using one-way or two-way ANOVA, respectively, followed by Šídák’s, Tukey’s, or Dunnett’s multiple comparisons test, as appropriate. The statistical tests used for individual experiments are specified in the corresponding figure legends. Data are presented as mean ± SEM unless otherwise indicated. Statistical significance was defined as *P* < 0.05. Significance is denoted as follows: \**P* < 0.05, \*\**P* < 0.01, \*\*\**P* < 0.001, and \*\*\*\**P* < 0.0001; ns, not significant.

## 3. Results

### 3.1. Metabolism-focused CRISPR screening identifies selenoprotein synthesis and PRDX1 as determinants of cellular resistance to Cu stress

To identify cellular processes that confer protection against Cu stress, we first sought to establish conditions under which intracellular Cu accumulation occurs without substantially compromising cellular fitness. Treatment of HEK293T cells with increasing concentrations of CuCl_2_ for 5 days revealed an overall concentration-dependent reduction in population doublings, with a relative plateau between 50 and 250 µM CuCl_2_, suggesting a potential adaptive response to Cu stress (Fig. 1A). Inductively coupled plasma mass spectrometry (ICP-MS) further confirmed a substantial increase in intracellular Cu abundance at 50 µM CuCl_2_ (Fig. 1B). Based on these observations, we selected 50 µM CuCl_2_ for subsequent genetic screening to interrogate the cellular mechanisms that confer resistance to Cu stress.

**Fig. 1.**
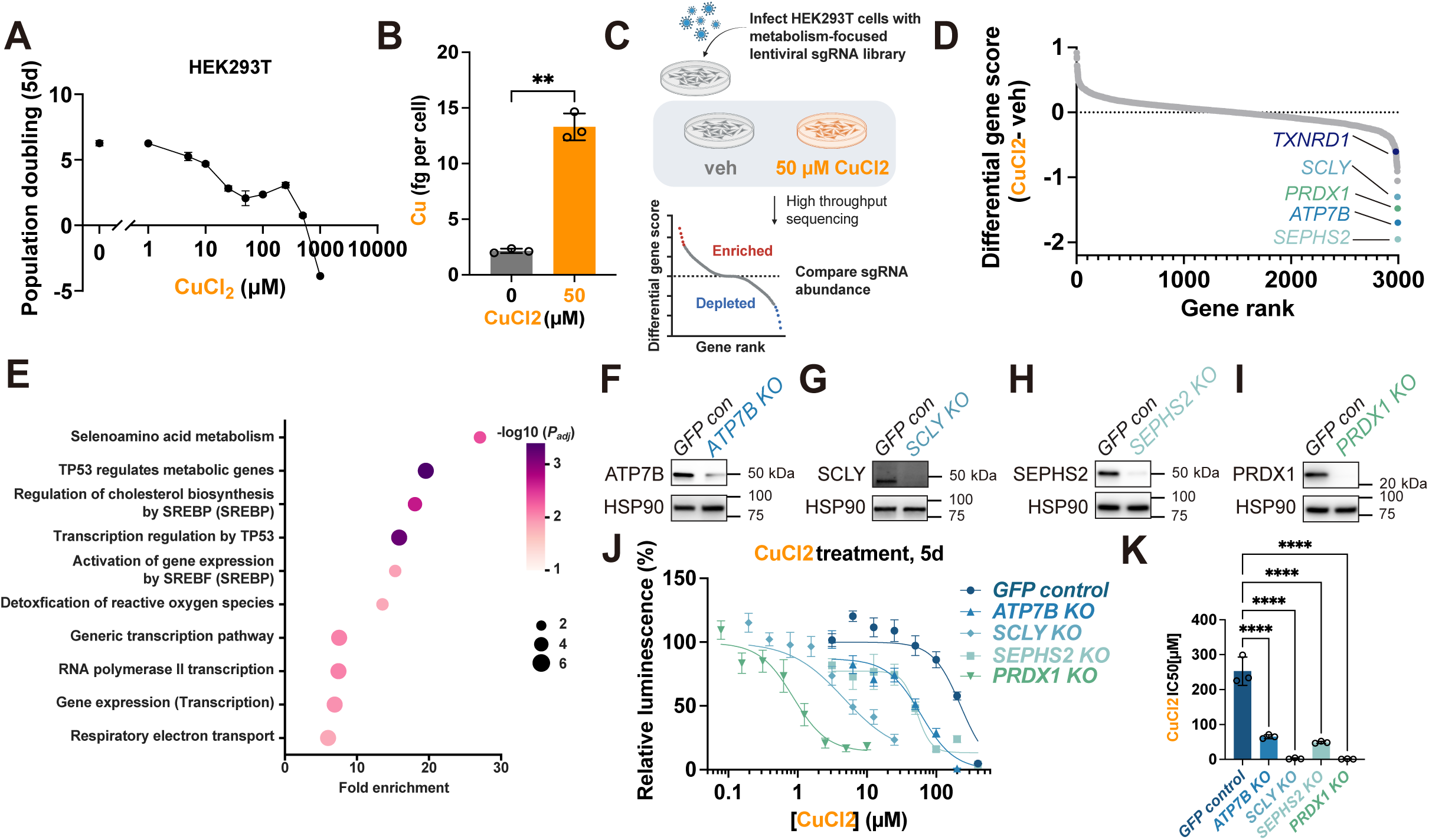
Metabolism-focused CRISPR screening identifies selenoprotein synthesis and PRDX1 as determinants of cellular resistance to Cu stress. **(A)** Relative cell viability of HEK293T cells treated with the indicated concentrations of CuCl_2_ for 5 days (n = 6). **(B)** Intracellular Cu abundance in HEK293T cells treated with vehicle or 50 µM CuCl_2_, as measured by inductively coupled plasma mass spectrometry (ICP-MS) (n = 3). **(C)** Schematic of the metabolism-focused CRISPR-Cas9 screen designed to identify genetic determinants of cellular resistance to Cu stress. **(D)** Ranked distribution of differential gene scores between CuCl_2_- and vehicle-treated cells. Selected genes whose depletion sensitizes cells to Cu are highlighted. **(E)** Reactome pathway enrichment analysis of the top 25 Cu-sensitizing hits. The x-axis indicates fold enrichment, dot size represents the number of genes associated with each pathway, and color indicates −log₁₀ of the adjusted P value. **(F–I)** Immunoblot validation of ATP7B **(F)**, SCLY **(G)**, SEPHS2 **(H)**, and PRDX1 **(I)** KO HEK293T cells. **(J)** Dose-response curves of *GFP control* and indicated *KO* cells following treatment with increasing concentrations of CuCl_2_ for 5 days. Relative cell viability was assessed using the CellTiter-Glo luminescent cell viability assay (n = 6). **(K)** Half-maximal inhibitory concentrations (IC₅₀) of CuCl_2_ for the indicated cell lines, derived from the dose-response curves in **(J)** and Fig. S1A–J. Statistical significance was determined using one-way ANOVA followed by Dunnett’s multiple comparisons test in **(A, K)** and a two-tailed unpaired t-test with Welch’s correction in **(B)**. Quantitative data are presented as mean ± SD. *P < 0.05, **P < 0.01, ***P < 0.001, ****P < 0.0001; ns, not significant.

We therefore performed a metabolism-focused CRISPR-Cas9 screen[36,37] in HEK293T cells using a lentiviral sgRNA library comprising approximately 30,000 guides. Following transduction, cells were cultured in the presence or absence of 50 µM CuCl_2_ for 14 population doublings, and sgRNA abundance was quantified by sequencing (Fig. 1C). Analysis of sgRNAs selectively depleted in Cu-treated cells identified genes whose loss compromised cellular fitness under conditions of elevated Cu availability (Fig. 1D). Among these genes was *ATP7B*, which encodes a Cu-transporting ATPase required for cellular Cu export[41], providing validation of the screening approach.

Pathway enrichment analysis of the top 25 Cu-sensitizing hits revealed enrichment of genes associated with selenoamino acid metabolism and reactive oxygen species detoxification, including *TXNRD1*, *SCLY*, *SEPHS2*, and PRDX1 (Fig. 1E). Notably, TXNRD1, SCLY, and SEPHS2 contribute to the utilization of Se for selenoprotein synthesis, suggesting that the capacity to maintain selenoprotein expression may be an important determinant of cellular resistance to Cu stress. To validate the screening results, we generated HEK293T cells lacking *ATP7B*, *SCLY*, *SEPHS2*, or *PRDX1* using CRISPR-Cas9 (Fig. 1F–I). Consistent with the screening results, loss of each of these proteins increased cellular sensitivity to CuCl₂ relative to control cells expressing an sgRNA targeting GFP (Fig. 1J,K and Fig. S1A–J). To determine whether the genetic dependencies identified in our screen also contribute to elesclomol-mediated cuproptosis, we generated *FDX1* KO cells, given the established requirement for FDX1 in this form of Cu-induced cell death[15]. Whereas loss of FDX1 conferred relative resistance to elesclomol-Cu, loss of *ATP7B*, *SCLY*, *SEPHS2*, or *PRDX1* did not confer a comparable degree of resistance (Fig. S2A,B). Together, these findings identify components of the selenoprotein synthesis pathway and PRDX1 as determinants of cellular fitness under conditions of elevated Cu availability. Together, these findings identify components of the selenoprotein synthesis pathway and PRDX1 as determinants of cellular fitness under conditions of elevated Cu availability.

### 3.2. Cu stress impairs selenoprotein synthesis through reduced UGA recoding

Given the requirement for components of the selenoprotein synthesis pathway in maintaining cellular resistance to Cu, we next asked whether Cu availability influences selenoprotein expression. Selenoprotein synthesis requires the utilization of organic or inorganic Se to generate Sec-tRNA, followed by the incorporation of Sec into nascent polypeptides through the recoding of in-frame UGA codons (Fig. 2A). Exposure of control HEK293T cells to CuCl_2_ reduced the abundance of several selenoproteins in a dose- and time-dependent manner (Fig. 2B and Fig. S3A–C). Interestingly, individual selenoproteins exhibited differential sensitivity to Cu exposure. Whereas TXNRD1 and SEPHS2 were preferentially maintained, the abundance of SELENON, GPX1, and GPX4 was reduced at lower concentrations of Cu (Fig. S3D–H). Notably, although *GPX1* and *GPX4* were represented in the sgRNA library, neither emerged as a Cu-sensitizing hit in our screen. The preferential identification of components of the selenoprotein synthesis machinery raises the possibility that the capacity to maintain selenoprotein expression, rather than the function of a single selenoprotein, contributes to cellular resistance to Cu stress.

**Fig. 2.**
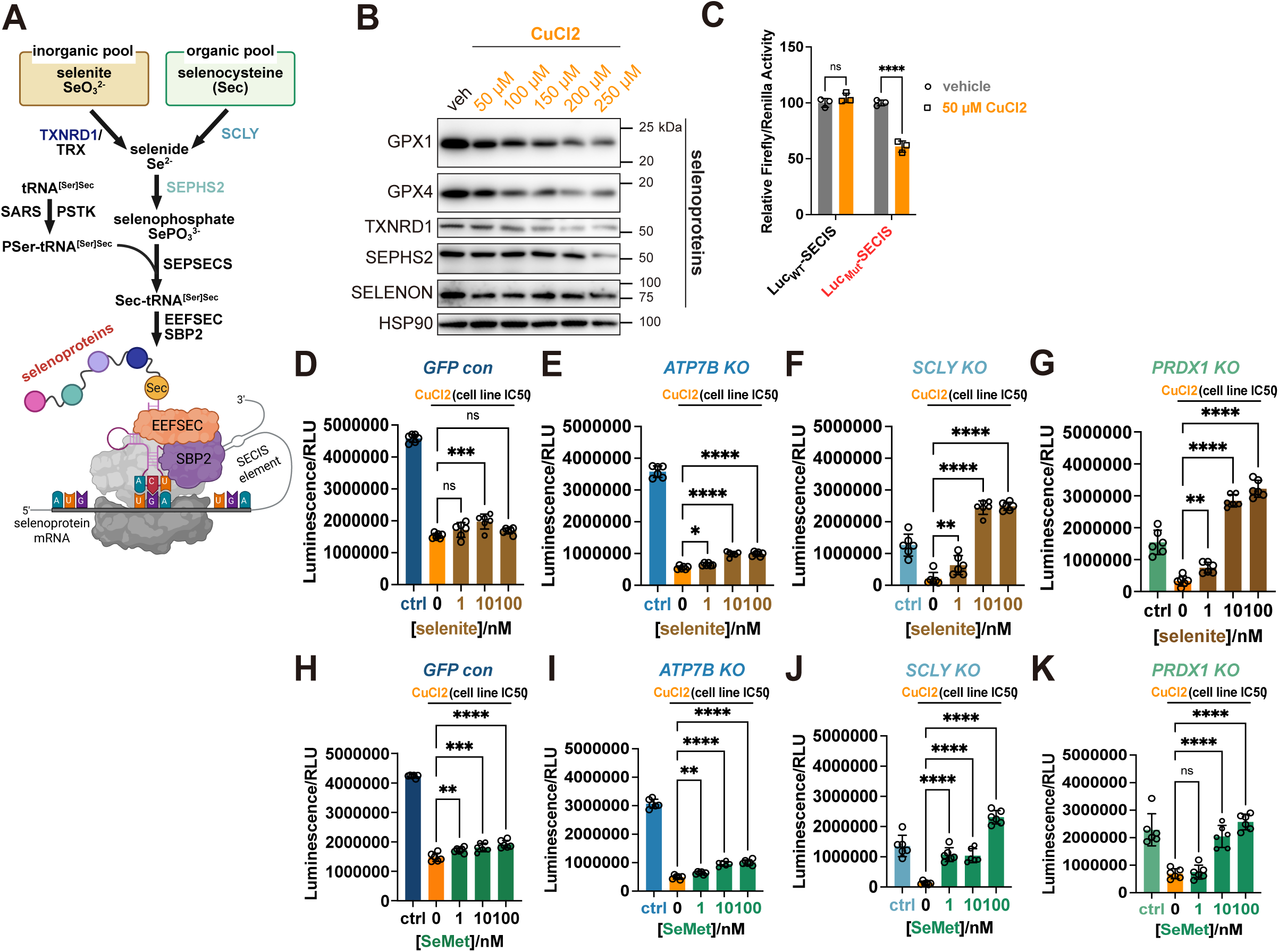
Cu stress impairs selenoprotein synthesis and reveals a role for PRDX1 in Se-dependent cellular fitness. **(A)** Schematic of the selenoprotein synthesis pathway, illustrating the convergence of organic and inorganic Se sources, generation of Sec-tRNA, and incorporation of Sec into nascent polypeptides. **(B)** Representative immunoblots of the indicated selenoproteins in GFP control cells treated with vehicle or increasing concentrations of CuCl_2_ for 2 days. **(C)** Relative firefly luciferase activity normalized to Renilla luciferase activity in GFP control cells expressing either Luc-_WT_-SECIS or Luc-_Mut_-SECIS following treatment with vehicle or 50 µM CuCl_2_ for 2 days (n = 3). **(D–K)** CellTiter-Glo luminescence measurements in *GFP control* **(D,H)**, *ATP7B KO* **(E,I)**, *SCLY KO* **(F,J)**, and *PRDX1 KO* **(G,K)** cells pretreated with the indicated concentrations of selenite **(D–G)** or selenomethionine (SeMet; **H–K)** for 12 h, followed by treatment with CuCl_2_ at the respective IC₅₀ concentration for each cell line for 5 days. Untreated cells served as controls (ctrl). Luminescence is expressed in relative light units (RLU; n = 6). Statistical significance was determined using two-tailed unpaired t-tests with Welch’s correction in **(C)** and one-way ANOVA followed by Dunnett’s multiple comparisons test in **(D–K)**. Quantitative data are presented as mean ± SD. *P < 0.05, **P < 0.01, ***P < 0.001, ****P < 0.0001; ns, not significant.

To determine whether Cu-induced reductions in selenoprotein abundance arise from impaired Sec incorporation, we utilized a firefly luciferase reporter developed by Monteleone-Haught *et* al., (in revision) in which the codon encoding Cys258 was replaced with an in-frame UGA codon and the GPX4 SECIS element was incorporated into the 3′ untranslated region, herein referred to as Luc-_Mut_-SECIS (Fig. S3I). As a control for UGA recoding-independent translation, we utilized a corresponding reporter retaining the wild-type Cys258 codon, herein referred to as Luc-_WT_-SECIS (Fig. S3I). Each reporter was stably co-expressed with Renilla luciferase as an internal control, and UGA recoding efficiency was assessed by measuring firefly luciferase activity normalized to Renilla luciferase activity. Cu treatment selectively reduced the activity of the UGA-containing reporter without appreciably altering the activity of the wild-type reporter (Fig. 2C), consistent with impaired UGA recoding.

Given that the loss of components of the selenoprotein synthesis pathway increased cellular sensitivity to Cu, we next asked whether increasing Se availability could mitigate this phenotype. Supplementation of control cells with either inorganic Se (selenite) or organic Se (selenomethionine; SeMet) increased selenoprotein abundance despite differences in intracellular Se accumulation (Fig. S4A and B). Supplementation with selenite or SeMet modestly increased cellular fitness during Cu exposure in control cells and cells lacking *ATP7B* (Fig. 2D,E,H,I), whereas more pronounced increases were observed in cells lacking *SCLY* or *PRDX1* (Fig. 2F,G,J,K). Interestingly, Se supplementation also increased cellular fitness in the absence of Cu exposure, particularly in SCLY- and PRDX1-deficient cells (Fig. S5A–H). These findings highlight the importance of Se availability in maintaining cellular fitness and suggest a previously unappreciated functional relationship between PRDX1 and Se-dependent cellular adaptation to Cu stress.

### 3.3. PRDX1 maintains selenoprotein synthesis during Cu stress

The ability of Se supplementation to mitigate the Cu sensitivity associated with loss of *PRDX1* prompted us to investigate whether PRDX1 contributes to the regulation of selenoprotein synthesis. Recent studies have identified a role for PRDX6 in facilitating Se utilization through the delivery of Se to SEPHS2. To determine whether other members of the peroxiredoxin family are functionally associated with the selenoprotein synthesis machinery, we performed FIREWORKS co-essentiality analysis[42]. Among the six members of the peroxiredoxin family, *PRDX1* and *PRDX6* exhibited predicted functional associations with components of the selenoprotein synthesis pathway (Fig. 3A and Fig. S6A-E). Consistent with these predicted functional relationships, analysis of gene expression data from DepMap revealed that *PRDX1* expression positively correlated with that of *SCLY* and *SEPHS2* across cancer cell lines (Fig. S6F and G).

**Fig. 3.**
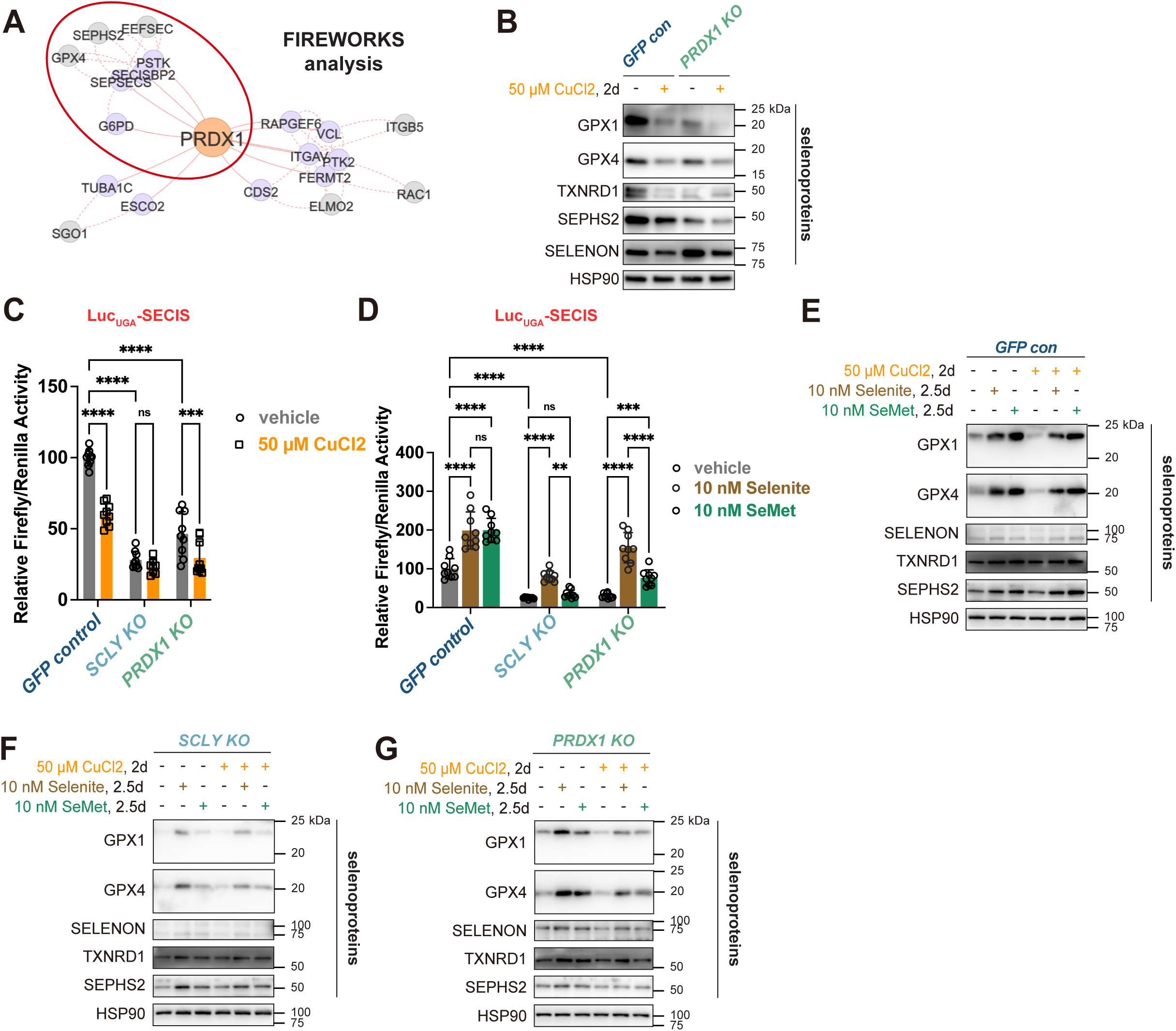
PRDX1 maintains UGA recoding efficiency and selenoprotein expression during Cu stress. **(A)** FIREWORKS co-essentiality analysis of the functional gene network associated with PRDX1. Genes associated with the selenoprotein synthesis pathway are highlighted by the red outline. **(B)** Immunoblots of the indicated selenoproteins in *GFP control* and *PRDX1 KO* cells treated with vehicle or 50 µM CuCl_2_ for 2 days. **(C)** Relative UGA recoding reporter activity in *GFP control*, *SCLY KO*, and *PRDX1 KO* cells treated with vehicle or 50 µM CuCl_2_ for 2 days (n = 9). **(D)** Relative UGA recoding reporter activity in *GFP control*, *SCLY KO*, and *PRDX1 KO* cells treated with vehicle, 10 nM selenite, or 10 nM SeMet for 2 days (n = 9). Firefly luciferase activity was normalized to Renilla luciferase activity in **(C,D)**. **(E–G)** Immunoblots of the indicated selenoproteins in *GFP control* **(E)**, *SCLY KO* **(F)**, and *PRDX1 KO* **(G)** cells pretreated with vehicle, 10 nM selenite, or 10 nM SeMet for 12 h, followed by treatment with vehicle or 50 µM CuCl_2_ for 2 days. Statistical significance was determined using two-way ANOVA followed by Tukey’s multiple comparisons test in **(C,D)**. Quantitative data are presented as mean ± SD. *P < 0.05, **P < 0.01, ***P < 0.001, ****P < 0.0001; ns, not significant.

Consistent with a role for PRDX1 in maintaining selenoprotein expression, loss of *PRDX1* reduced the basal abundance of most selenoproteins, including GPX1, GPX4, TXNRD1and SEPHS2, a phenotype that was exacerbated upon Cu exposure (Fig. 3B). To determine whether PRDX1 influences the utilization of Se for selenoprotein synthesis, we examined the kinetics of selenoprotein accumulation following selenite supplementation. In control cells, increased abundance of GPX1, GPX4, TXNRD1, and SEPHS2 was detected within 4 h of selenite supplementation. In contrast, loss of PRDX1 delayed the induction of GPX1 and GPX4 until 8 h, while induction of TXNRD1 and SEPHS2 was not detected over the time course examined (Fig. S7A). Although Cu exposure did not appreciably delay the onset of selenoprotein accumulation in control cells, induction of the examined selenoproteins was not detected in PRDX1-deficient cells under these conditions (Fig. S7B). These findings suggest that PRDX1 is particularly important for maintaining the capacity for selenoprotein synthesis during Cu stress.

To determine whether changes in transcript abundance could account for the reduced abundance of selenoproteins associated with loss of PRDX1, we performed RNA sequencing in the presence and absence of Cu. Loss of PRDX1 elicited differential effects on the abundance of individual selenoprotein-encoding transcripts (Fig. S8A–F). Notably, the reductions in selenoprotein abundance were not consistently accompanied by corresponding reductions in transcript abundance, suggesting that post-transcriptional mechanisms contribute to the observed changes in selenoprotein expression.

We next considered whether loss of PRDX1 altered cellular Se availability. ICP-MS analysis revealed comparable basal Se abundance in control and PRDX1-deficient cells (Fig. S9A). Further, the protective effect of Se supplementation in PRDX1-deficient cells occurred without a corresponding reduction in intracellular Cu accumulation (Fig. S9B). These findings suggest that Se-mediated protection from Cu stress does not arise from reduced cellular Cu abundance.

Given these observations, we directly examined the contribution of PRDX1 to UGA recoding. Similar to loss of *SCLY*, loss of *PRDX1* reduced basal UGA recoding efficiency. However, whereas Cu treatment did not further reduce UGA recoding in cells lacking *SCLY*, Cu exposure exacerbated the defect in *PRDX1*-deficient cells (Fig. 3C). Supplementation with either selenite or SeMet enhanced UGA recoding efficiency to a similar extent in control cells, whereas cells lacking *SCLY* preferentially responded to selenite, consistent with the role of SCLY in organic Se utilization. Interestingly, both sources of Se also enhanced UGA recoding in PRDX1-deficient cells, although a greater response was observed following selenite supplementation (Fig. 3D). Neither source of Se appreciably altered the activity of the wild-type luciferase reporter (Fig. S10). Although increasing Se availability largely maintained selenoprotein abundance during Cu exposure in control cells, the ability of either Se source to sustain selenoprotein expression was compromised in the absence of PRDX1 (Fig. 3E–G). Together, these findings identify a role for PRDX1 in maintaining the translational capacity for selenoprotein synthesis, particularly under conditions of elevated Cu availability.

### 3.4. The TXNRD1–TXN1–PRDX1 redox axis contributes to the maintenance of selenoprotein expression during Cu stress

To mechanistically interrogate the contribution of PRDX1 to selenoprotein synthesis, we first examined the relationship between Cu availability and the established function of PRDX1 in H_2_O_2_ metabolism. The peroxidase activity of PRDX1 relies on oxidation of its peroxidatic cysteine (Cys52), followed by the formation of an intermolecular disulfide bond with its resolving cysteine (Cys173). Regeneration of reduced PRDX1 is mediated by thioredoxin (TXN1), which is in turn maintained in its reduced state by TXNRD1 (Fig. 4A)[43]. Cu exposure increased the abundance of disulfide-linked PRDX1 dimers without appreciably altering total PRDX1 protein levels, an effect also observed following treatment with H_2_O_2_ or the TXNRD inhibitor auranofin (Fig. 4B). Given previous studies demonstrating that Cu can inhibit TXNRD1 activity[44,45], we hypothesized that Cu-induced perturbation of the TXNRD1-TXN1-PRDX1 redox axis contributes to impaired selenoprotein synthesis. Consistent with this hypothesis, pharmacological inhibition of TXNRD1 with TRi-1 or thioredoxin with PX-12 reduced the abundance of several selenoproteins, recapitulating aspects of the response to Cu exposure (Fig. 4C).

**Fig. 4.**
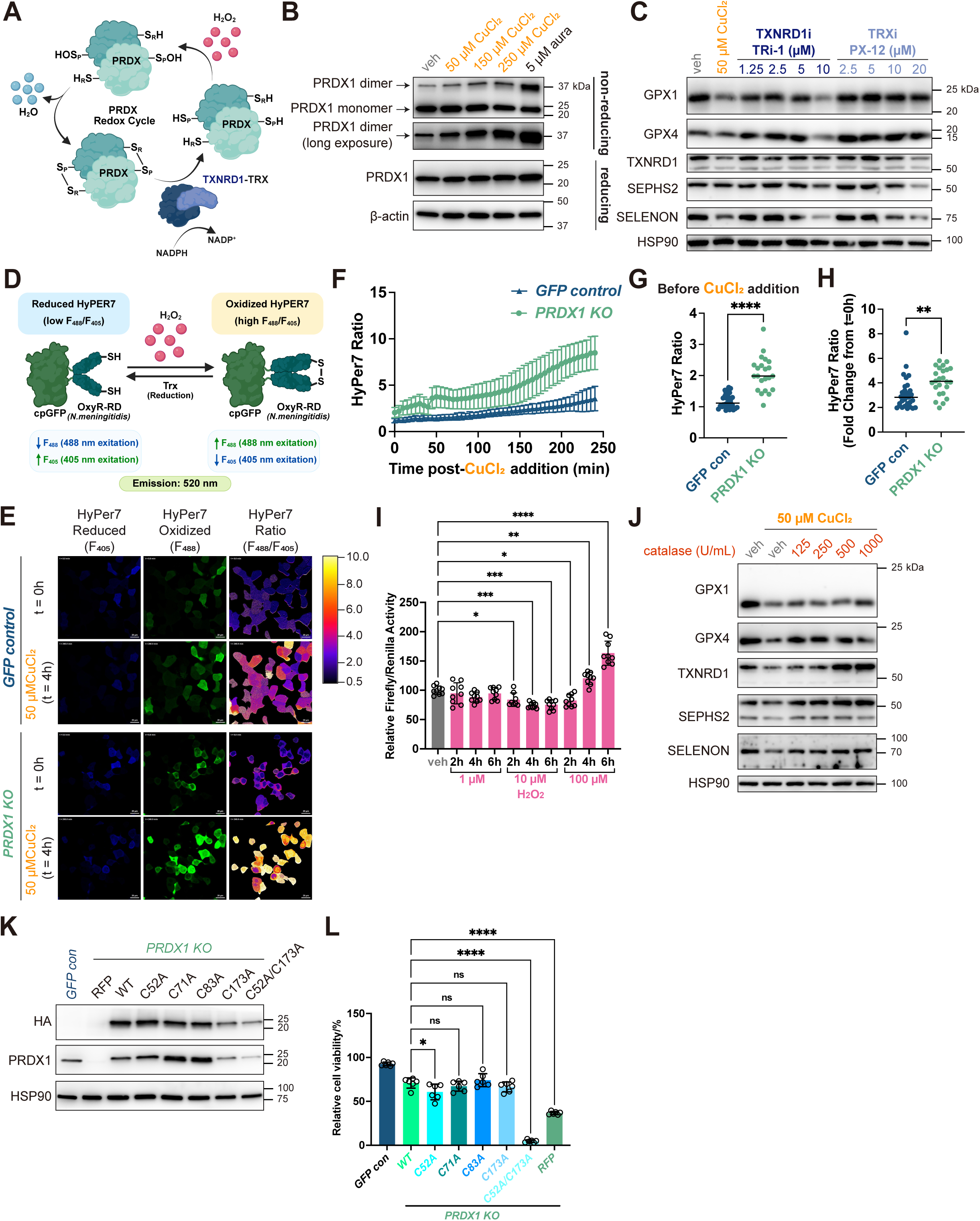
The TXNRD1–TXN1–PRDX1 redox axis contributes to the maintenance of selenoprotein expression during Cu stress. **(A)** Schematic of the PRDX catalytic cycle and regeneration of reduced PRDX through the NADPH-dependent thioredoxin reductase–thioredoxin system. **(B)** Immunoblots of PRDX1 under non-reducing and reducing conditions in GFP control cells treated with vehicle or the indicated concentrations of auranofin, H_2_O_2_, or CuCl_2_. Cells were exposed to vehicle or CuCl_2_ for 2 days or to auranofin or H_2_O_2_ for 2 h. **(C)** Immunoblots of the indicated selenoproteins in GFP control cells treated with vehicle, 50 µM CuCl_2_, or the indicated concentrations of the TXNRD1 inhibitor TRi-1 or thioredoxin inhibitor PX-12. **(D)** Schematic of the genetically encoded, ratiometric H_2_O_2_sensor HyPer7. **(E–H)** Live-cell confocal imaging of *GFP control* and *PRDX1 KO* cells expressing HyPer7 during exposure to 50 µM CuCl_2_ for 4 h. Images were acquired at 5 min intervals from five imaging fields per cell line. Cells that could be continuously tracked throughout the imaging period were included in the analysis, yielding 30 *GFP control* and 22 *PRDX1 KO* cells. **(E)** Representative fluorescence images acquired at baseline and after 4 h of Cu exposure, showing fluorescence following excitation at 405 nm (F_405_) or 488 nm (F_488_) and the corresponding ratiometric images (F_488_/F_405_). **(F)** Time-dependent changes in the HyPer7 fluorescence ratio following CuCl_2_ addition. **(G)** Quantification of the HyPer7 fluorescence ratio prior to Cu exposure. **(H)** Fold change in the HyPer7 fluorescence ratio after 4 h of Cu exposure relative to baseline. **(I)** Relative UGA recoding reporter activity in GFP control cells treated with vehicle or the indicated concentrations of H_2_O_2_ for 2, 4, or 6 h (n = 8–9). **(J)** Immunoblots of the indicated selenoproteins in GFP control cells cultured in medium containing the indicated concentrations of catalase and subsequently treated with vehicle or 50 µM CuCl_2_ for 2 days. **(K)** Immunoblot validation of *PRDX1 KO* cells re-expressing wild-type (WT) *PRDX1* or the indicated *PRDX1* cysteine mutants. **(L)** Relative cell viability of *GFP control* and *PRDX1 KO* cells expressing WT PRDX1, the indicated PRDX1 cysteine mutants, or RFP following treatment with 100 µM CuCl_2_ for 5 days, as assessed by the CellTiter-Glo luminescent cell viability assay (n = 6). Statistical significance was determined using two-tailed unpaired t-tests with Welch’s correction in **(G,H)** and one-way ANOVA followed by Dunnett’s multiple comparisons test in **(I,L)**. Quantitative data are presented as mean ± SD. *P < 0.05, **P < 0.01, ***P < 0.001, ****P < 0.0001; ns, not significant.

To determine whether perturbation of this redox axis was accompanied by alterations in intracellular H_2_O_2_ homeostasis, we monitored the oxidation state of the genetically encoded H_2_O_2_ sensor HyPer7 (Fig. 4D and E and Fig. S11)[46]. Oxidation of HyPer7 increases fluorescence upon excitation at 488 nm while decreasing fluorescence upon excitation at 405 nm, with both signals measured at an emission wavelength of approximately 520 nm. The ratio of fluorescence intensities upon excitation at 488 nm and 405 nm (HyPer7 ratio) was therefore used as a readout of intracellular H_2_O_2_ levels (Fig. S11A-C, Supplementary Video S1-3). Whereas the HyPer7 fluorescence ratio remained relatively stable in vehicle-treated control cells over the 4 h imaging period (Fig. S11D–F and Supplementary Video S4-6), Cu exposure increased HyPer7 oxidation in both control and PRDX1-deficient cells (Fig. 4E,F, Fig. S11G,H and Supplementary Video S7-12). Loss of *PRDX1* was associated with an elevated basal HyPer7 ratio and an enhanced response to Cu exposure (Fig. 4G and H), consistent with impaired H_2_O_2_ homeostasis.

We next asked whether alterations in H_2_O_2_ abundance could contribute to the impairment of UGA recoding observed following Cu exposure. Interestingly, H_2_O_2_ elicited concentration- and time-dependent changes in UGA recoding efficiency. Whereas exposure to 10 µM H₂O₂ reduced UGA recoding, treatment with 100 µM H_2_O_2_ elicited a biphasic response characterized by an initial reduction followed by a subsequent increase in recoding efficiency (Fig. 4I and Fig. S12). Given previous reports that H_2_O_2_-induced oxidative stress can enhance UGA recoding[47], these findings suggest that the relationship between H_2_O_2_ and selenoprotein synthesis is dependent on the magnitude and duration of the redox perturbation. Consistent with a contribution of H_2_O_2_ to Cu-mediated suppression of selenoprotein synthesis, catalase treatment attenuated the reduction in selenoprotein abundance following Cu exposure (Fig. 4J).

To investigate the contribution of the cysteine residues of PRDX1 to cellular resistance to Cu, we reconstituted PRDX1-deficient cells with wild-type PRDX1, individual cysteine mutants (C52A, C71A, C83A, and C173A), or a double mutant targeting both catalytic cysteine residue (C52A/C173A) (Fig. 4K). Re-expression of wild-type PRDX1 largely restored cellular resistance to Cu. Whereas mutation of Cys52 modestly impaired the protective capacity of PRDX1, individual mutation of Cys71, Cys83, or Cys173 did not appreciably alter protection relative to wild-type PRDX1. In contrast, simultaneous mutation of Cys52 and Cys173 abolished the protective effect of PRDX1 (Fig. 4L). These findings identify the catalytic cysteine residues as important determinants of PRDX1-dependent cellular resistance to Cu stress. Together, these data implicate the TXNRD1–TXN1–PRDX1 redox axis in maintaining selenoprotein expression and cellular fitness in response to Cu-induced oxidative stress.

### 3.5. PRDX1 preserves SBP2 abundance during Cu-induced oxidative stress

Given the impairment in UGA recoding associated with Cu exposure and loss of PRDX1, we next examined the molecular machinery required for Sec incorporation. UGA recoding relies on the coordinated activities of SBP2 and EEFSEC, which facilitate the recognition of the SECIS element and the delivery of Sec-tRNA to the ribosome, respectively. Interestingly, SBP2 has previously been identified as a redox-sensitive protein whose subcellular localization is regulated in response to oxidative stress[48]. Consistent with a redox-dependent mechanism of translational regulation, exposure to either Cu or H₂O₂ promoted nuclear accumulation of SBP2 (Fig. 5A). Subcellular fractionation further revealed increased nuclear abundance of both SBP2 and EEFSEC following Cu treatment (Fig. 5B).

**Fig. 5.**
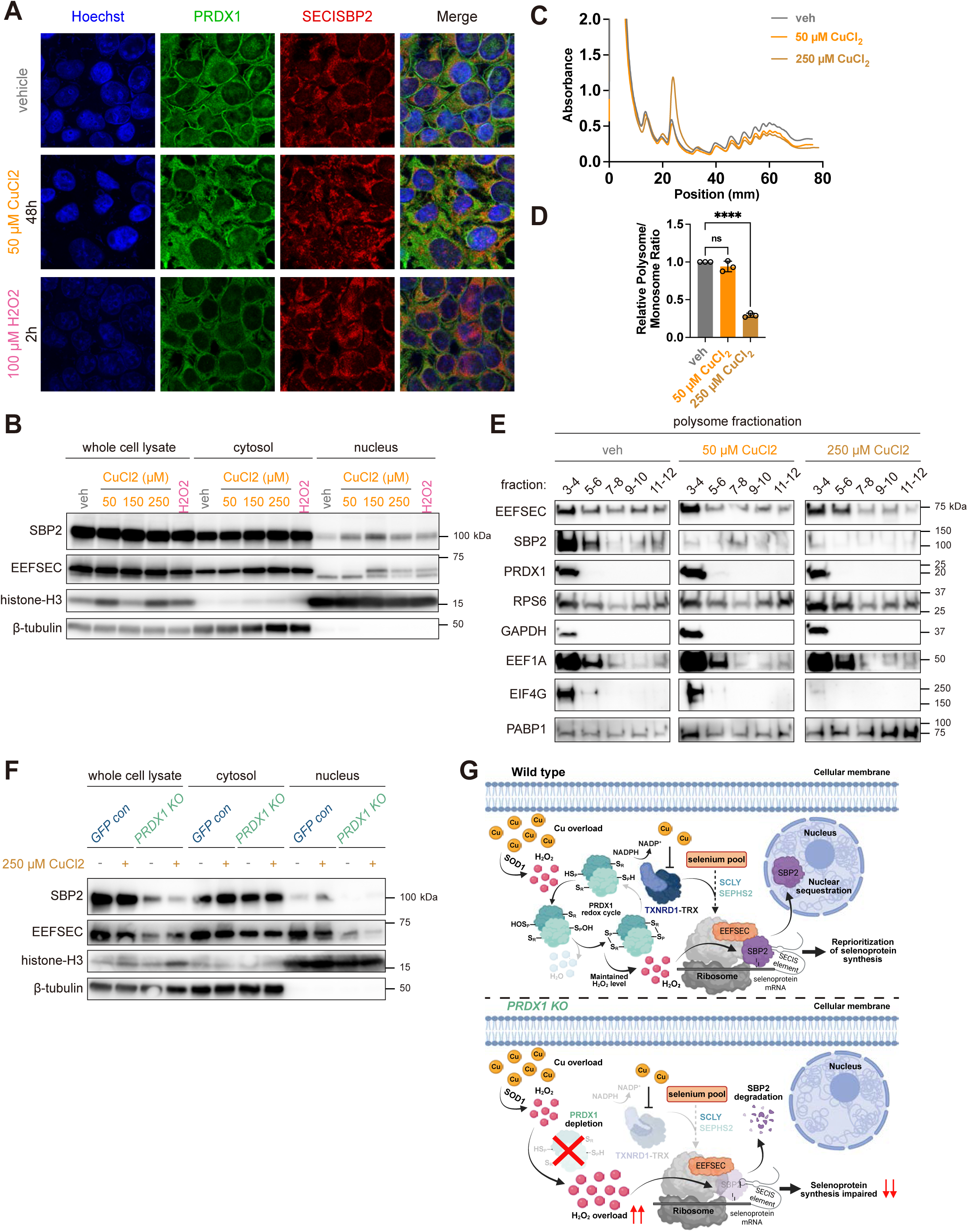
PRDX1 preserves SBP2 abundance during Cu-induced oxidative stress. **(A)** Representative immunofluorescence images showing the subcellular distribution of PRDX1 and SECIS-binding protein 2 (SBP2) in *GFP control* cells treated with vehicle, 50 µM CuCl_2_ for 48 h, or 100 µM H_2_O_2_ for 2h. Nuclei were counterstained with a fluorescent DNA-binding dye. **(B)** Immunoblots of SBP2, EEFSEC, and PRDX1 in whole-cell lysates and cytosolic and nuclear fractions of *GFP control* cells treated with vehicle, the indicated concentrations of CuCl_2_ for 2 days, or 100 µM H_2_O_2_ for 2 h. Histone H3 and β-tubulin served as markers of the nuclear and cytosolic fractions, respectively. **(C)** Representative polysome profiles of GFP control cells treated with vehicle, 50 µM CuCl_2_, or 250 µM CuCl_2_ for 2 days. **(D)** Quantification of polysome-to-monosome ratios normalized to vehicle-treated control cells (n = 3). **(E)** Immunoblots of the indicated proteins in polysome fractions isolated from GFP control cells treated with vehicle or the indicated concentrations of CuCl_2_. **(F)** Immunoblots of SBP2, EEFSEC, and PRDX1 in whole-cell lysates and cytosolic and nuclear fractions of GFP control and PRDX1 KO cells treated with vehicle or 250 µM CuCl_2_ for 2 days. Histone H3 and β-tubulin served as markers of the nuclear and cytosolic fractions, respectively. **(G)** Proposed model of PRDX1-dependent maintenance of selenoprotein synthesis during Cu stress. Cu-induced perturbation of the TXNRD1–TXN1–PRDX1 redox axis alters H₂O₂ homeostasis and the subcellular distribution of the Sec incorporation machinery. Loss of PRDX1 exacerbates these redox perturbations and compromises SBP2 abundance, further limiting the cellular capacity for selenoprotein synthesis and resistance to Cu stress. Statistical significance was determined using one-way ANOVA followed by Dunnett’s multiple comparisons test in **(D)**. Quantitative data are presented as mean ± SD. ****P < 0.0001; ns, not significant.

To determine whether redistribution of the Sec incorporation machinery was accompanied by changes in ribosomal engagement, we performed polysome profiling. Whereas exposure to 50 µM CuCl₂ did not significantly alter the polysome-to-monosome ratio, treatment with 250 µM CuCl₂ significantly reduced this ratio (Fig. 5C,D). Cu exposure also altered the distribution of SBP2 and EEFSEC across ribosomal fractions (Fig. 5E). At the higher concentration of Cu, changes in the fractionation patterns of additional translation-associated proteins, including EIF4G and PABP1, were also observed (Fig. 5E). These findings, together with the nuclear accumulation of SBP2 and EEFSEC, suggest that Cu stress alters the ribosomal engagement of components of the Sec incorporation machinery, with higher concentrations of Cu eliciting broader perturbations of the translational machinery.

Given the role of PRDX1 in maintaining selenoprotein expression during Cu stress, we next asked whether loss of PRDX1 altered the subcellular distribution of SBP2. Interestingly, the nuclear accumulation of SBP2 observed following Cu exposure in control cells was not observed in PRDX1-deficient cells. Instead, Cu exposure reduced total SBP2 abundance in the absence of PRDX1 (Fig. 5F). Given the previously described redox sensitivity of SBP2, these findings raise the possibility that PRDX1 limits oxidative destabilization of SBP2 during Cu stress, thereby preserving components of the machinery required for selenoprotein synthesis. Together, our findings support a model in which Cu-induced perturbation of the TXNRD1–TXN1–PRDX1 redox axis influences the subcellular distribution of the Sec incorporation machinery and limits selenoprotein synthesis. In the absence of PRDX1, impaired H₂O₂ homeostasis and reduced SBP2 abundance further compromise the cellular capacity for selenoprotein synthesis, contributing to increased sensitivity to Cu stress (Fig. 5G).

## 4. Discussion

Our study identifies a previously unappreciated relationship between Cu homeostasis, redox signaling, and the translational regulation of selenoprotein synthesis. Using a metabolism-focused genetic screen, we identified components of the selenoprotein synthesis pathway and PRDX1 as determinants of cellular resistance to Cu stress. Interrogation of this functional relationship revealed that Cu impairs selenoprotein synthesis at the level of UGA recoding and that PRDX1 contributes to maintaining the cellular capacity for selenoprotein expression under these conditions. These findings provide a molecular framework for understanding how perturbations in the homeostasis of one essential micronutrient influence the utilization of another through redox-dependent regulation of protein synthesis.

Recent efforts to define the molecular consequences of Cu accumulation have largely focused on mechanisms of Cu-induced cell death[15]. Our findings highlight the importance of understanding the cellular processes that buffer changes in Cu availability before the onset of overt toxicity. Notably, genetic disruption of the selenoprotein synthesis pathway or loss of PRDX1 increased cellular sensitivity to CuCl₂ but did not appreciably alter sensitivity to Cu delivered by elesclomol. These observations suggest that distinct genetic dependencies emerge in response to different modes of Cu accumulation and raise the possibility that the cellular mechanisms that enable adaptation to elevated Cu availability are mechanistically distinct from those governing ionophore-induced cuproptosis.

The functional relationship between Cu and Se metabolism has previously been recognized, particularly in the context of disorders of Cu homeostasis[21,22]. However, the molecular mechanisms that couple Cu availability to selenoprotein expression remain incompletely defined. Our findings demonstrate that the effects of Cu on selenoprotein abundance extend to the translational machinery required for Sec incorporation. Interestingly, individual selenoproteins exhibited differential sensitivity to Cu, with TXNRD1 and SEPHS2 preferentially maintained relative to several other selenoproteins. Given their respective roles in Se utilization and selenoprotein synthesis, maintenance of these proteins may serve to preserve the capacity for selenoprotein production during periods of Cu stress. Further investigation into the mechanisms underlying this differential sensitivity may provide insight into how cells prioritize the synthesis of individual selenoproteins in response to changes in metal availability.

A particularly interesting finding of our study is the requirement for PRDX1 in maintaining selenoprotein expression. PRDX6 was recently identified as a regulator of selenoprotein synthesis through its ability to facilitate Se utilization by SEPHS2[33–35]. Although loss of either PRDX1 or PRDX6 compromises selenoprotein expression, our findings suggest that PRDX1 may regulate this process through a distinct mechanism involving cellular redox homeostasis and the regulation of UGA recoding. Consistent with this model, the reduction in selenoprotein abundance associated with loss of PRDX1 occurred without a corresponding reduction in total cellular Se content. Moreover, pharmacological disruption of the TXNRD1–TXN1 redox system phenocopied aspects of the loss of PRDX1, and modulation of H_2_O_2_ abundance influenced selenoprotein expression. Thus, peroxiredoxins may support selenoprotein synthesis at distinct regulatory steps, either through facilitating Se delivery or through maintaining the redox environment required for efficient Sec incorporation.

The contribution of the TXNRD1–TXN1–PRDX1 redox axis to selenoprotein expression raises the possibility that selenoproteins participate in establishing the redox environment required for their own synthesis. Given that TXNRD1 is itself a selenoprotein, perturbation of this regulatory relationship may amplify the consequences of Cu-induced oxidative stress by compromising the synthesis of proteins required to maintain cellular redox homeostasis. The preferential maintenance of TXNRD1 and SEPHS2 abundance during Cu stress may therefore be particularly important for preserving the cellular capacity for selenoprotein synthesis.

Interestingly, the effects of H₂O₂ on UGA recoding were dependent on both the concentration and duration of exposure. Together with previous reports that oxidative stress can enhance Sec incorporation[47], our findings suggest that redox-dependent regulation of selenoprotein expression may reflect a balance between adaptive signaling and oxidative perturbation of the Sec incorporation machinery. Defining the molecular basis of these differential responses may provide insight into how cells coordinate selenoprotein synthesis with changes in redox demand.

Our findings further implicate the redox-sensitive Sec incorporation machinery as a potential regulatory node linking Cu stress to selenoprotein expression. Cu-induced redistribution of SBP2 and EEFSEC, together with altered ribosome engagement, is consistent with a mechanism through which changes in cellular redox state influence selenoprotein translation. Notably, impairment of UGA recoding occurred at a concentration of Cu that did not significantly alter the polysome-to-monosome ratio or the activity of the wild-type luciferase reporter, suggesting that the specialized machinery required for Sec incorporation may be particularly sensitive to Cu stress. At higher Cu concentrations, the reduction in the polysome-to-monosome ratio suggests that these effects extend to broader alterations in ribosomal engagement. Interestingly, loss of PRDX1 resulted in reduced SBP2 abundance rather than the nuclear accumulation observed in control cells following Cu exposure. One possibility is that redox-dependent redistribution of SBP2 provides a reversible mechanism for limiting selenoprotein translation while preserving the machinery required for its subsequent restoration[48]. In the absence of PRDX1, excessive oxidative stress may instead compromise the stability of this machinery, limiting the ability of cells to maintain or recover selenoprotein synthesis. Defining the molecular determinants of SBP2 redistribution and stability, and whether PRDX1 directly or indirectly influences these processes, will be important in establishing the contribution of this regulatory mechanism to cellular adaptation.

The functional relationship between Cu homeostasis and selenoprotein synthesis described here may have implications for pathological conditions characterized by dysregulated Cu availability. In Wilson disease, hepatic Cu accumulation is associated with reduced circulating SELENOP and alterations in systemic Se homeostasis[21]. Our findings raise the possibility that, in addition to perturbing Se distribution, excessive Cu accumulation compromises the intrinsic capacity of cells to synthesize selenoproteins, thereby exacerbating oxidative stress and tissue injury. The requirement for selenoprotein synthesis in maintaining cellular fitness may also be particularly relevant in cancer, where alterations in metal homeostasis and increased demands on redox-regulatory pathways contribute to metabolic adaptation[1,49]. Indeed, dependencies on Se metabolism and selenoprotein synthesis have emerged as vulnerabilities in cancer cells[50,51]. Whether the capacity of tumor cells to accommodate changes in Cu availability is similarly dependent on PRDX1-mediated maintenance of selenoprotein synthesis warrants further investigation. More broadly, these findings suggest that the pathological consequences of dysregulated Cu homeostasis may arise, in part, from interference with other micronutrient-dependent cellular processes. As our mechanistic studies were conducted primarily in HEK293T cells, the extent to which PRDX1-dependent regulation of selenoprotein synthesis contributes to cellular adaptation in other cell types and in pathological states of Cu accumulation remains to be established.

## 5. Conclusions

Collectively, our findings expand the biological functions of PRDX1 beyond its established role in peroxide metabolism to include the maintenance of selenoprotein synthesis. By linking Cu availability to the redox-dependent regulation of specialized translational machinery, our study reveals a previously unappreciated mechanism through which the homeostasis of one essential micronutrient influences the utilization of another. More broadly, these findings highlight the importance of functional interactions between micronutrients in shaping cellular adaptation to metabolic and oxidative stress.

### CRediT authorship contribution statement

**Yu-Xuan Chang:** Writing – original draft, Writing – review & editing, Visualization, Methodology, Investigation, Formal analysis, Data curation. **Frederick S. Yen:** Methodology, Investigation, Formal analysis. **Nora T. Kiledjian**: Methodology, Investigation. **Alyssa B. Monteleone-Haught:** Resources. **Ryan W. Martin:** Methodology, Investigation. **Edward J. Hartsough:** Writing – review, Supervision, Resources. **Chang Jiang:** Supervision, Resources, Methodology. **Crystal S. Conn:** Supervision, Resources, Methodology. **Kivanç Birsoy:** Supervision, Resources, Funding acquisition, Methodology, Conceptualization. **Donita C. Brady:** Conceptualization, Methodology, Formal analysis, Visualization, Writing – original draft, Writing – review & editing, Supervision, Resources, Project administration, Funding acquisition.

### Ethics declaration

All experiments involving recombinant nucleic acids and lentiviral vectors were conducted in accordance with institutional biosafety guidelines and approved by the Institutional Biosafety Committee (IBC) at the University of Pennsylvania. This study did not involve human participants or animal experimentation; therefore, Institutional Review Board (IRB) and Institutional Animal Care and Use Committee (IACUC) approvals were not required.

### Declaration of generative AI and AI-assisted technologies in the manuscript preparation process

During the preparation of this work, the author(s) used ChatGPT-6.2 and Claude Sonnet 4.6 for language editing. After using these tools, the authors reviewed and edited the content and take full responsibility for the content of the published article.

## Acknowledgments

We thank Deb S. Sneddon, George M. Burslem, and Isaac S. Harris for administrative, technical support, discussions, and/or review of the manuscript. This work was supported by grants from the National Institutes of Health (NIH), including the National Institute of General Medical Sciences (T32-GM152349 to the Weill Cornell/Rockefeller/Sloan Kettering Tri-Institutional MD-PhD Program in support of FSY, R35-GM165628 to CJ, R35-GM154896 to CSC, and R35-GM124749 to DCB), the National Cancer Institute (F31-CA298575 to NTK and R01-CA282901 to EJH), and the National Institute of Diabetes and Digestive and Kidney Diseases (F30-DK145140 to FSY) Additional support was provided by the Sidney Kimmel Comprehensive Cancer Center (EJH), the Department of Pharmacology & Physiology at Drexel University College of Medicine (EJH), Pechenik Montague Investigator Award at the University of Pennsylvania Perelman School of Medicine (DCB), and the Pew Innovation Fund of The Pew Charitable Trusts (DCB and KB).

## Appendix A. Supplementary data

Appendix B. Supplementary videos

Appendix C. Supplementary files

## Data availability

The data supporting the findings of this study are available within the article and its supplementary materials. Raw and processed sequencing data generated from the metabolism-focused CRISPR-Cas9 screen and bulk RNA sequencing have been deposited in the NCBI Gene Expression Omnibus (GEO). Accession numbers will be provided upon acceptance. Gene expression and dependency data analyzed in this study are publicly available through the Cancer Dependency Map (DepMap; https://depmap.org/portal/). Additional data and reagents generated in this study are available from the corresponding author upon reasonable request.

---

**Fig. S1. Cellular sensitivity to CuCl₂ in GFP control and KO cells.**

**(A–J)** CuCl_2_ dose-response curves from two additional independent experiments in *GFP control* **(A,B)**, *ATP7B KO* **(C,D)**, *SCLY KO* **(E,F)**, *SEPHS2 KO* **(G,H)**, and *PRDX1 KO* **(I,J)** cells treated with the indicated concentrations of CuCl_2_ for 5 days. Relative cell viability was assessed using the CellTiter-Glo luminescent cell viability assay (n = 6 per condition). Quantitative data are presented as mean ± SD.

**Fig. S2. Cellular sensitivity to elesclomol-Cu in GFP control and KO cells.**

**(A)** Immunoblot validation of FDX1 depletion in *FDX1 KO* HEK293T cells. **(B)** Dose-response curves of *GFP control*, *ATP7B KO*, *SCLY KO*, *SEPHS2 KO*, *PRDX1 KO*, and *FDX1 KO* cells treated with the indicated concentrations of elesclomol-Cu (1:1 molar ratio) for 5 days. Relative cell viability was assessed using the CellTiter-Glo luminescent cell viability assay (n = 6 per condition). Half-maximal inhibitory concentrations (IC₅₀) are indicated for each cell line. Quantitative data are presented as mean ± SD.

**Fig. S3. Concentration- and time-dependent effects of Cu exposure on selenoprotein abundance.**

**(A,B)** Immunoblots of the indicated selenoproteins in *GFP control* cells treated with vehicle or increasing concentrations of CuCl_2_. **(C)** Immunoblots of the indicated selenoproteins in *GFP control* cells treated with 50 µM CuCl_2_ for the indicated durations. **(D–H)** Quantification of the relative abundance of SELENON **(D)**, GPX1 **(E)**, GPX4 **(F)**, SEPHS2 **(G)**, and TXNRD1 **(H)** in *GFP control* cells treated with the indicated concentrations of CuCl_2_. Protein abundance was normalized to that of vehicle-treated cells. **(I)** Schematic of the firefly luciferase-based UGA recoding reporter system adapted from Monteleone-Haught *et* al. (in revision). Both reporters contain the GPX4 SECIS element in the 3′ untranslated region and either the wild-type firefly luciferase coding sequence or a coding sequence harboring an in-frame UGA codon at position 258, herein referred to as Luc-_WT_-SECIS and Luc-_Mut_-SECIS, respectively.

**Fig. S4. Effects of Se supplementation on intracellular Se abundance and selenoprotein expression.**

**(A)** Intracellular Se abundance in GFP control cells treated with vehicle, 10 nM sodium selenite, or 10 nM SeMet, as measured by ICP-MS (n = 3). **(B)** Immunoblots of the indicated selenoproteins in GFP control cells treated with vehicle, 10 nM sodium selenite, or 10 nM SeMet for 2 days.

**Fig. S5. Effects of Se supplementation on basal cellular fitness in GFP control and KO cells.**

**(A–H)** CellTiter-Glo luminescence measurements in *GFP control* **(A,B)**, *ATP7B KO* **(C,D)**, *SCLY KO* **(E,F)**, and *PRDX1 KO* **(G,H)** cells supplemented with the indicated concentrations of sodium selenite **(A,C,E,G)** or SeMet **(B,D,F,H)** in the absence of Cu treatment. Luminescence is expressed in relative light units (RLU; n = 6 per condition).

**Fig. S6. Functional associations between peroxiredoxins and components of the selenoprotein synthesis pathway.**

**(A–E)** FIREWORKS co-essentiality networks associated with PRDX2 **(A)**, PRDX3 **(B)**, PRDX4 **(C)**, PRDX5 **(D)**, and PRDX6 **(E)**. Genes associated with the selenoprotein synthesis pathway are highlighted by the red outline. **(F,G)** Correlation of PRDX1 abundance with SCLY **(F)** or SEPHS2 **(G)** abundance across cancer cell lines using DepMap data. Correlation coefficients (R) and corresponding P values are indicated.

**Fig. S7. Effects of PRDX1 depletion and Cu stress on the kinetics of selenoprotein induction following Se supplementation.**

**(A,B)** Immunoblots of the indicated selenoproteins in *GFP control* and *PRDX1 KO* cells treated with vehicle **(A)** or 50 µM CuCl_2_ **(B)** for 2 days, followed by supplementation with 10 nM sodium selenite for 1, 2, 4, or 8h. Cells that did not receive supplemental Se served as controls. GAPDH served as a loading control.

**Fig. S8. Effects of PRDX1 depletion and Cu exposure on selenoprotein-encoding transcripts.**

**(A–F)** RNA sequencing analysis of transcript abundance for *GPX1* **(A)**, *GPX4* **(B)**, *SELENON* **(C)**, *SEPHS2* **(D)**, *TXNRD1* **(E)**, and *SELENOP* **(F)** in *GFP control* and *PRDX1 KO* cells treated with vehicle or 50 µM CuCl₂.

**Fig. S9. Effects of PRDX1 depletion and Se supplementation on intracellular Se and Cu abundance.**

**(A)** Basal intracellular Se abundance in *GFP control* and *PRDX1 KO* cells, as measured by ICP-MS (n = 3). (B) Intracellular Cu abundance in *GFP control* and *PRDX1 KO* cells treated with vehicle, sodium selenite, SeMet, or CuCl_2_, alone or in the indicated combinations, as measured by ICP-MS (n = 3).

**Fig. S10. Effects of Se supplementation on wild-type luciferase reporter activity.**

Relative firefly luciferase activity normalized to Renilla luciferase activity in cells expressing the Luc-_WT_-SECIS reporter following treatment with vehicle, 10 nM sodium selenite, or 10 nM SeMet (n = 9).

**Fig. S11. Live-cell imaging of H₂O₂-dependent HyPer7 oxidation in GFP control and PRDX1 KO cells.**

**(A–C)** Live-cell confocal imaging of *GFP control* cells expressing HyPer7 following exposure to 10 µM H_2_O_2_ for 10 min. **(A)** Representative fluorescence images acquired at baseline and after 10 min of H_2_O_2_ exposure, showing fluorescence following excitation at 405 nm or 488 nm and the corresponding ratiometric images. **(B**) Time-dependent changes in the HyPer7 fluorescence ratio following H_2_O_2_ addition. **(C)** Paired measurements of the HyPer7 fluorescence ratio in individual cells at baseline and after 10 min of H₂O₂ exposure. **(D–F)** Live-cell confocal imaging of *GFP control* cells expressing HyPer7 during vehicle treatment for 4 h. **(D)** Representative fluorescence images acquired at baseline and after 4 h of vehicle treatment. **(E)** Time-dependent changes in the HyPer7 fluorescence ratio during vehicle treatment. **(F)** Paired measurements of the HyPer7 fluorescence ratio in individual cells at baseline and after 4 h of vehicle treatment. **(G,H)** Paired measurements of the HyPer7 fluorescence ratio in individual *GFP control* **(G)** and *PRDX1 KO* **(H)** cells at baseline and after 4 h of exposure to 50 µM CuCl_2_. Each connected pair of points represents an individual cell.

**Fig. S12. Concentration- and time-dependent effects of H_2_O_2_ exposure on wild-type luciferase reporter activity.**

Relative firefly luciferase activity normalized to Renilla luciferase activity in cells expressing the Luc-_WT_-SECIS reporter following treatment with vehicle or 1, 10, or 100 µM H_2_O_2_ for 2, 4, or 6 h (n = 6).

**Supplementary Movies 1-3.** Time-lapse fluorescence imaging of HyPer7 in *GFP* control cells treated with 10 µM H_2_O_2_ for 10 min. Fluorescence images acquired at 405 nm (Movie 1) and 488 nm (Movie 2) excitation, and the corresponding 488/405 nm fluorescence ratio images (Movie 3).

**Supplementary Movies 4-6.** Time-lapse fluorescence imaging of HyPer7 in *GFP* control cells treated with vehicle for 4 h. Fluorescence images acquired at 405 nm (Movie 4) and 488 nm (Movie 5) excitation, and the corresponding 488/405 nm fluorescence ratio images (Movie 6).

**Supplementary Movies 7-9.** Time-lapse fluorescence imaging of HyPer7 in *GFP* control cells treated with 50 µM CuCl_2_ for 4 h. Fluorescence images acquired at 405 nm (Movie 7) and 488 nm (Movie 8) excitation, and the corresponding 488/405 nm fluorescence ratio images (Movie 9).

**Supplementary Movies 10-12.** Time-lapse fluorescence imaging of HyPer7 in *PRDX1* KO cells treated with 50 µM CuCl_2_ for 4 h. Fluorescence images acquired at 405 nm (Movie 10) and 488 nm (Movie 11) excitation, and the corresponding 488/405 nm fluorescence ratio images (Movie 12).

**Supplementary File 1.** Metabolism-focused CRISPR-Cas9 screening data, related to Fig. 1. Excel workbook containing sgRNA sequencing read counts, individual sgRNA scores, and gene-level scores from the metabolism-focused CRISPR-Cas9 screen. Differential gene scores were calculated by subtracting the gene score in vehicle-treated cells from that in cells treated with 50 µM CuCl₂. Gene-level scores following exclusion of intergenic control sgRNAs are provided separately and were used for downstream pathway enrichment analysis.

**Supplementary File 2.** Pathway enrichment analysis, related to Fig. 1. R script used to perform Gene Ontology (GO) and Reactome pathway enrichment analyses and visualization of the CRISPR-Cas9 screening data.

**Supplementary File 3.** Bulk RNA sequencing data, related to Fig. S8. Excel workbook containing gene-level transcript abundance data from GFP control and PRDX1 KO HEK293T cells treated with vehicle or CuCl_2_. The dataset includes Ensembl gene identifiers and gene-level abundance estimates for three replicates per genotype and treatment condition.

**Supplementary File 4.** HyPer7 fluorescence image processing, related to Fig. 4 and Fig. S11. Groovy-based ImageJ script used to process HyPer7 time-lapse fluorescence images and generate ratiometric images from fluorescence intensities acquired at excitation wavelengths of 488 and 405 nm (F_488_/_F405_).

