## Supplementary figures and images for "Peroxiredoxin 1 sustains selenoprotein synthesis to promote cellular resistance to copper stress"

### Supplementary Figure 1

#### Chang et al. Figure S1

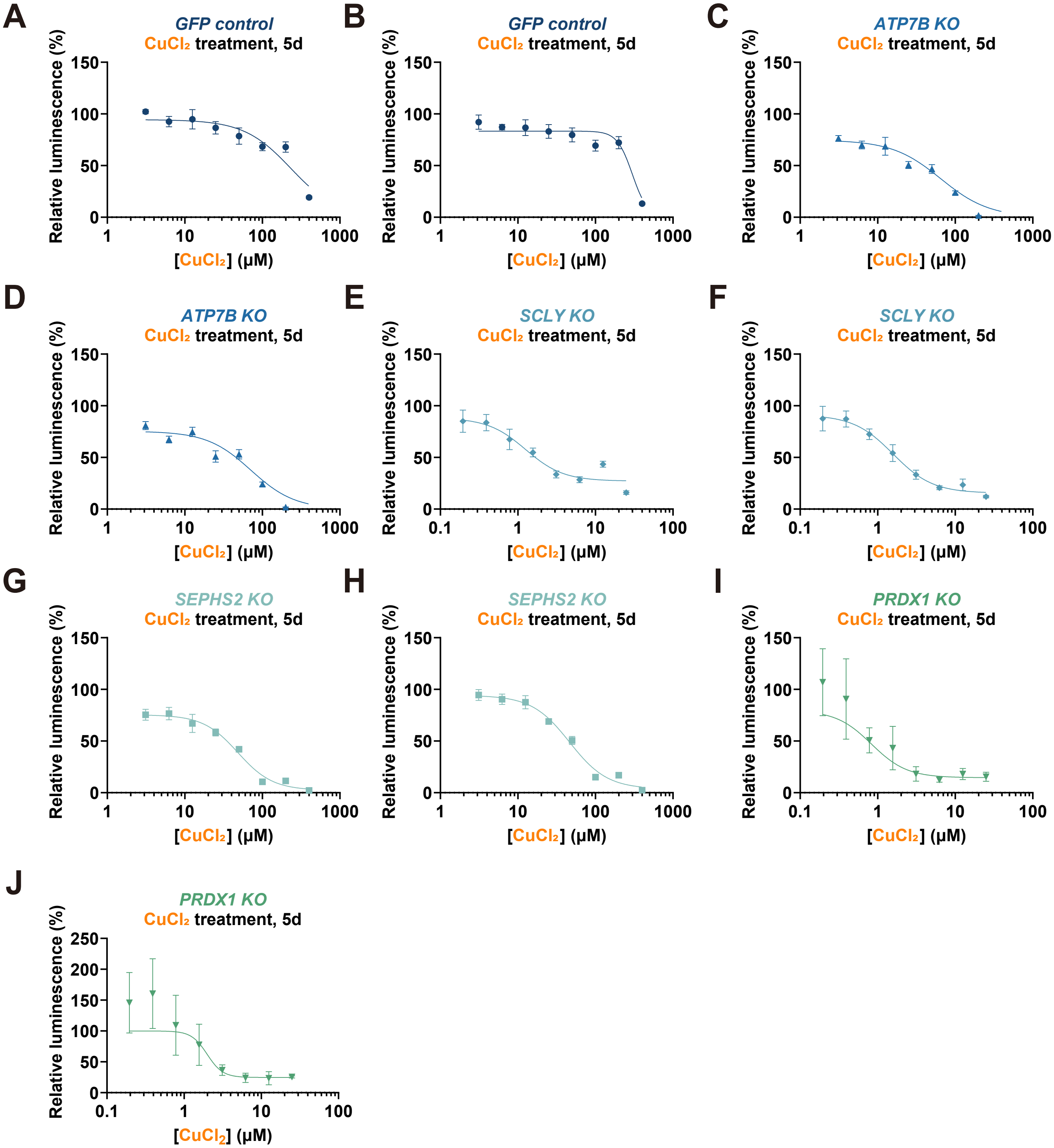

### Supplementary Figure 2

#### Chang et al. Figure S2

**A**

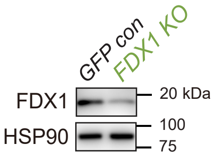


**B**

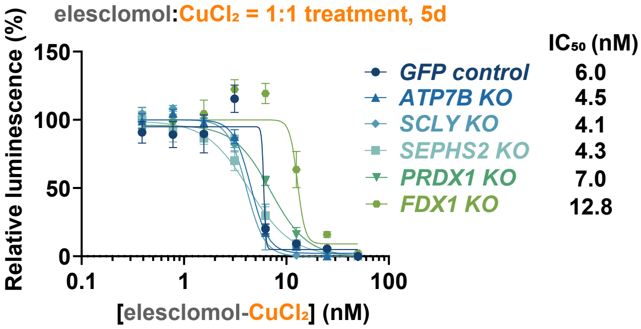


| | $IC_{50}$ (nM) |
|---|---|
| *GFP control* | 6.0 |
| *ATP7B KO* | 4.5 |
| *SCLY KO* | 4.1 |
| *SEPHS2 KO* | 4.3 |
| *PRDX1 KO* | 7.0 |
| *FDX1 KO* | 12.8 |

### Supplementary Figure 3

#### Chang et al. Figure S3

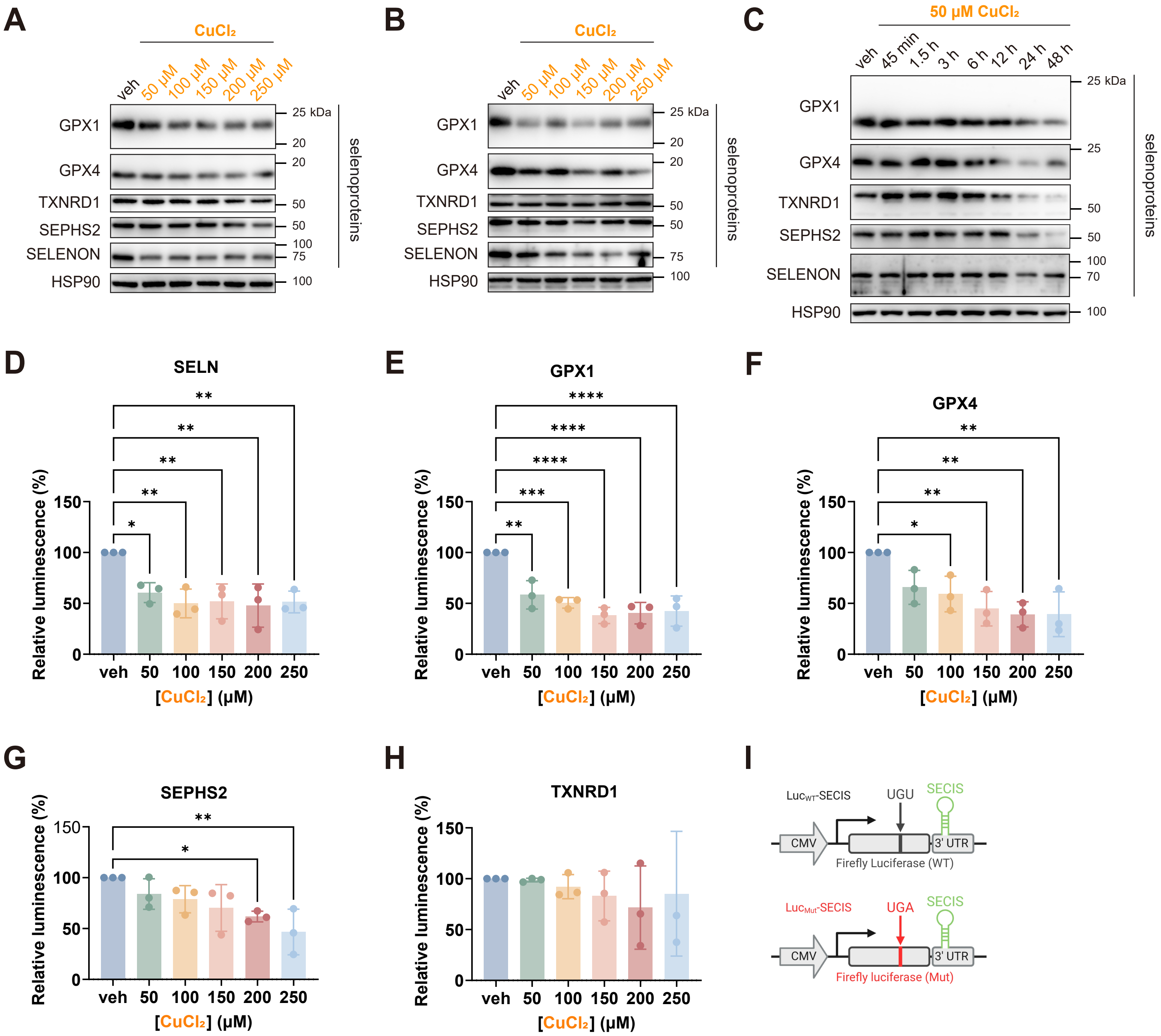

### Supplementary Figure 4

#### Chang et al. Figure S4

**A**

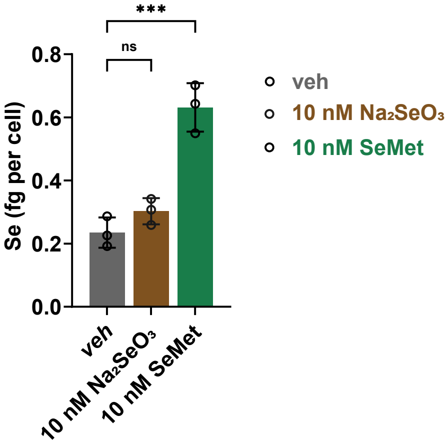


**B**

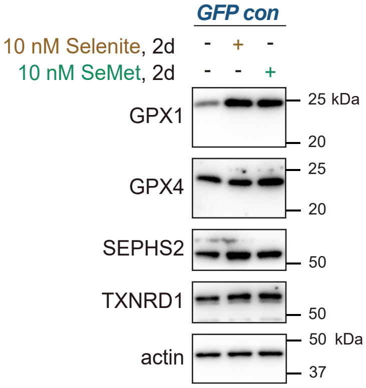

### Supplementary Figure 5

#### Chang et al. Figure S5

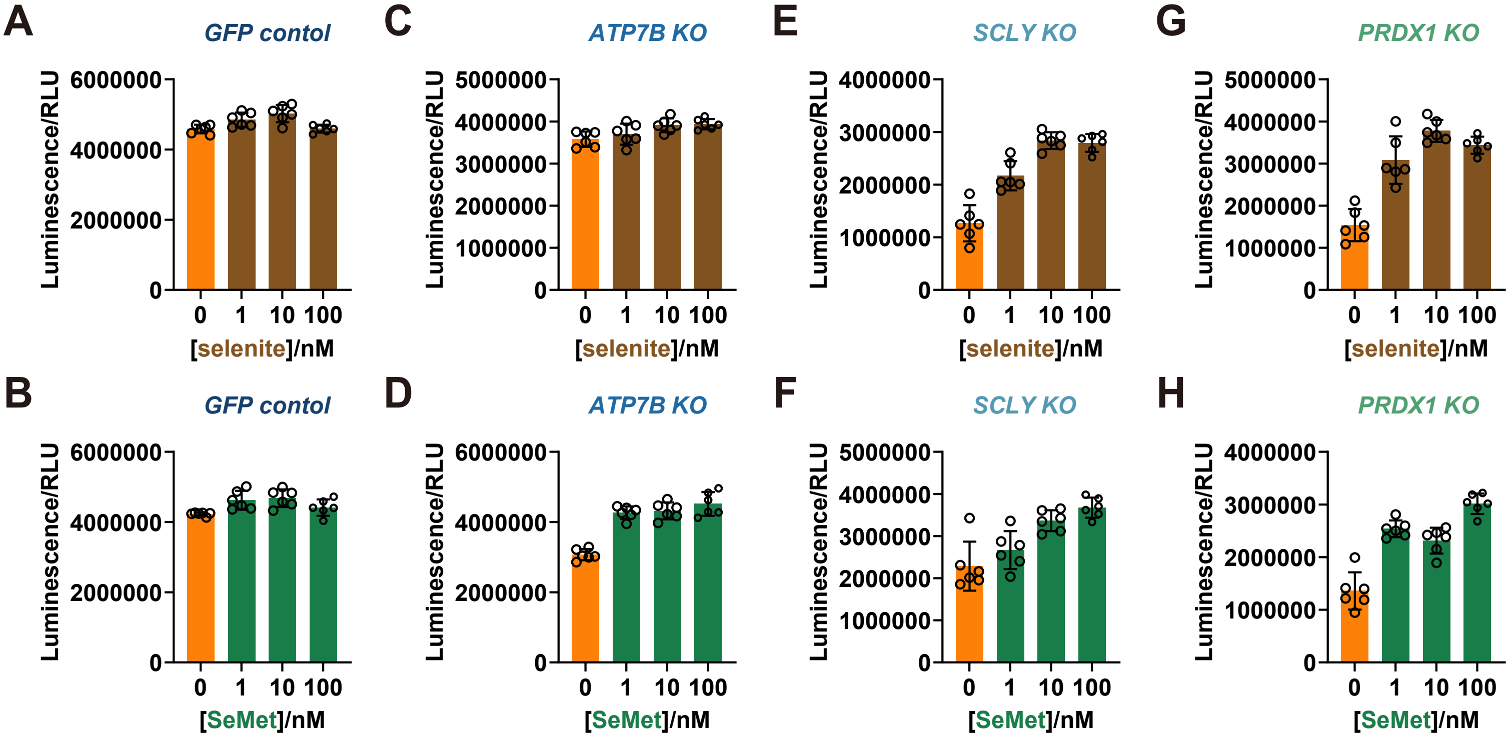

### Supplementary Figure 6

#### Chang et al. Figure S6

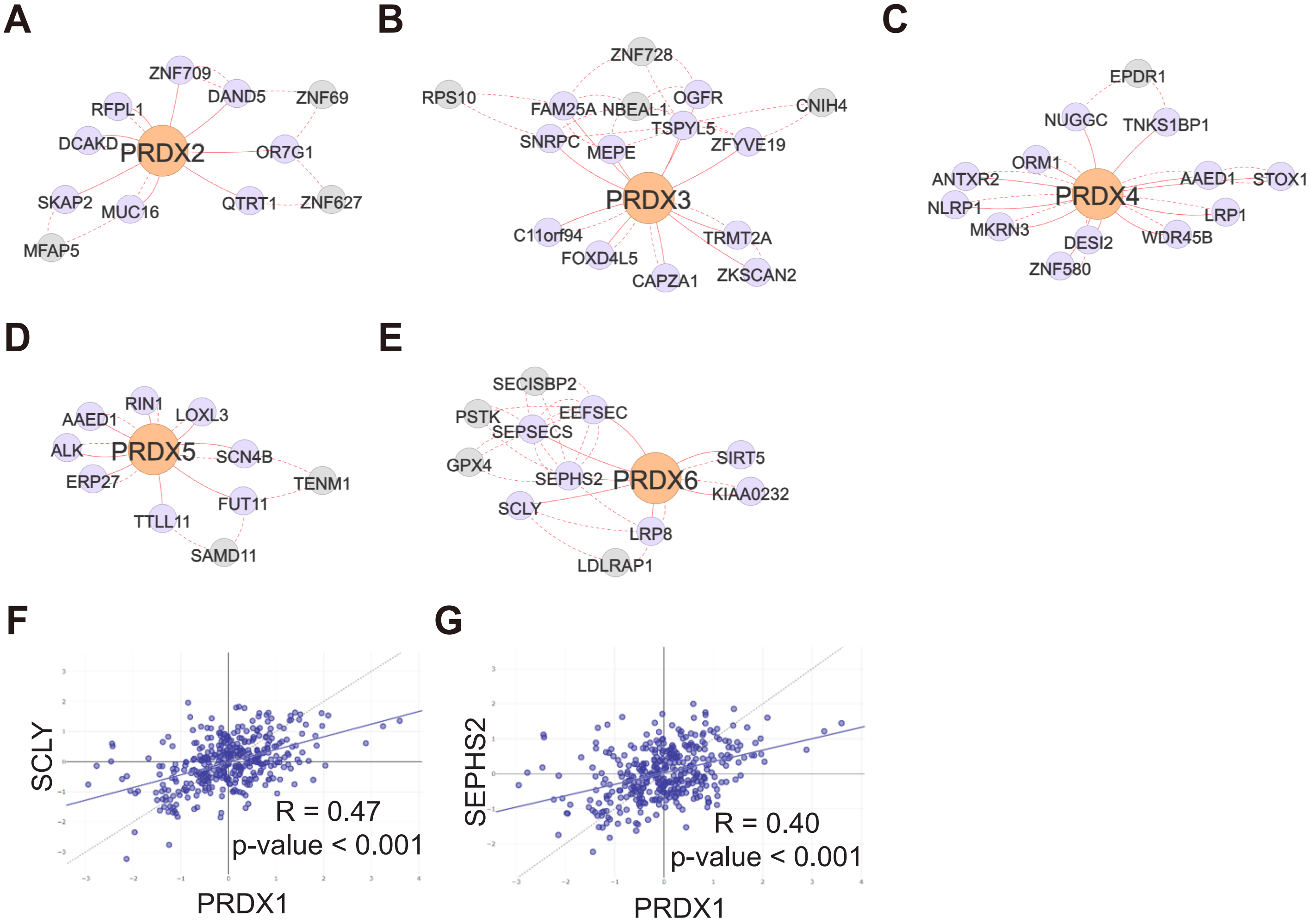

### Supplementary Figure 7

#### Chang et al. Figure S7

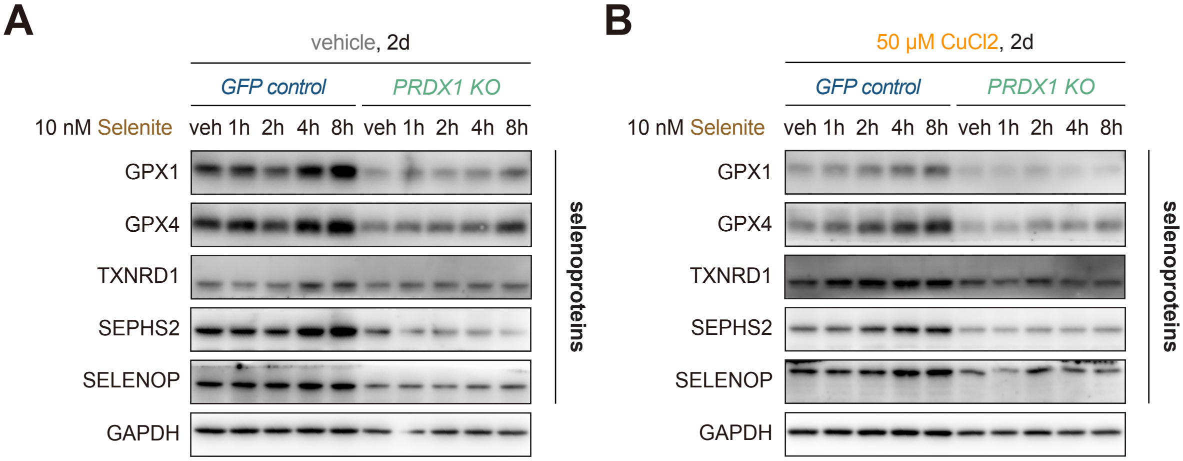

### Supplementary Figure 8

#### Chang et al. Figure S8

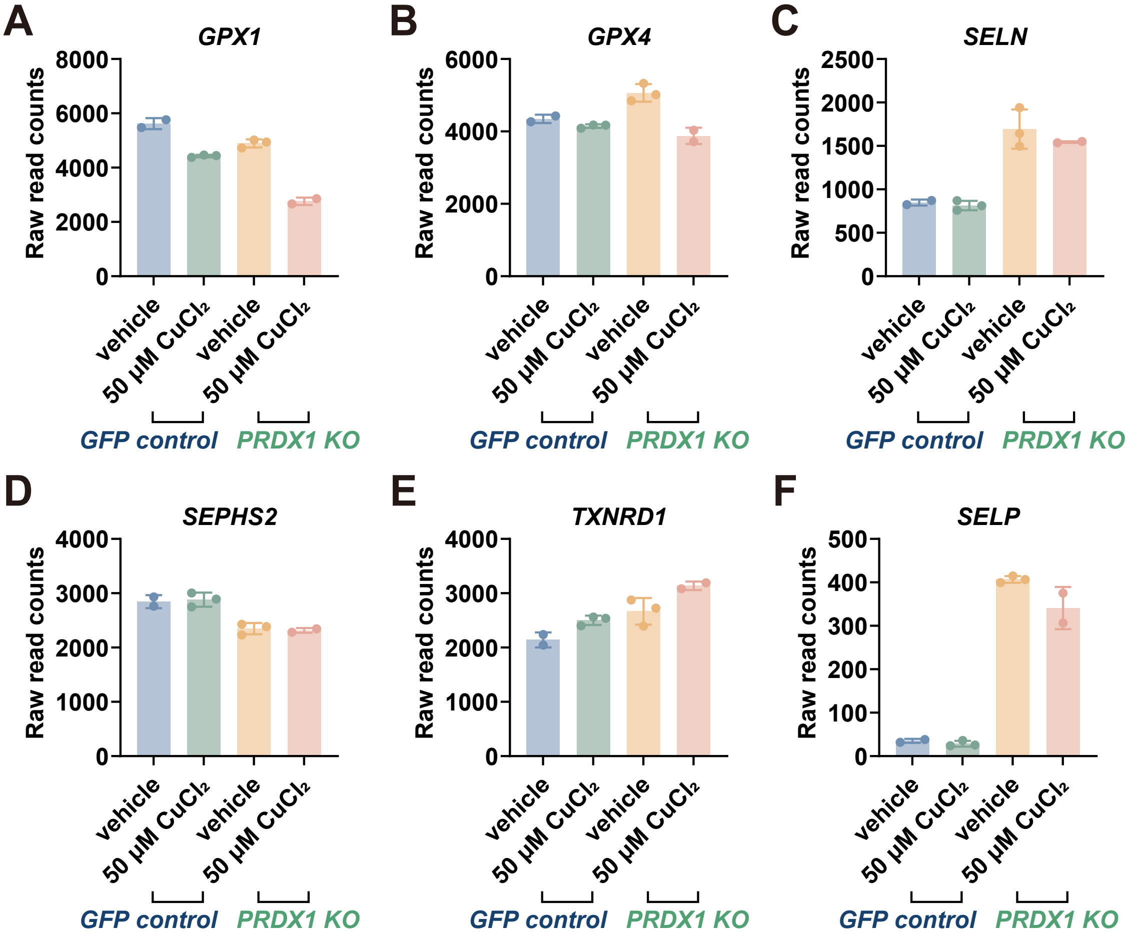

### Supplementary Figure 9

#### Chang et al. Figure S9

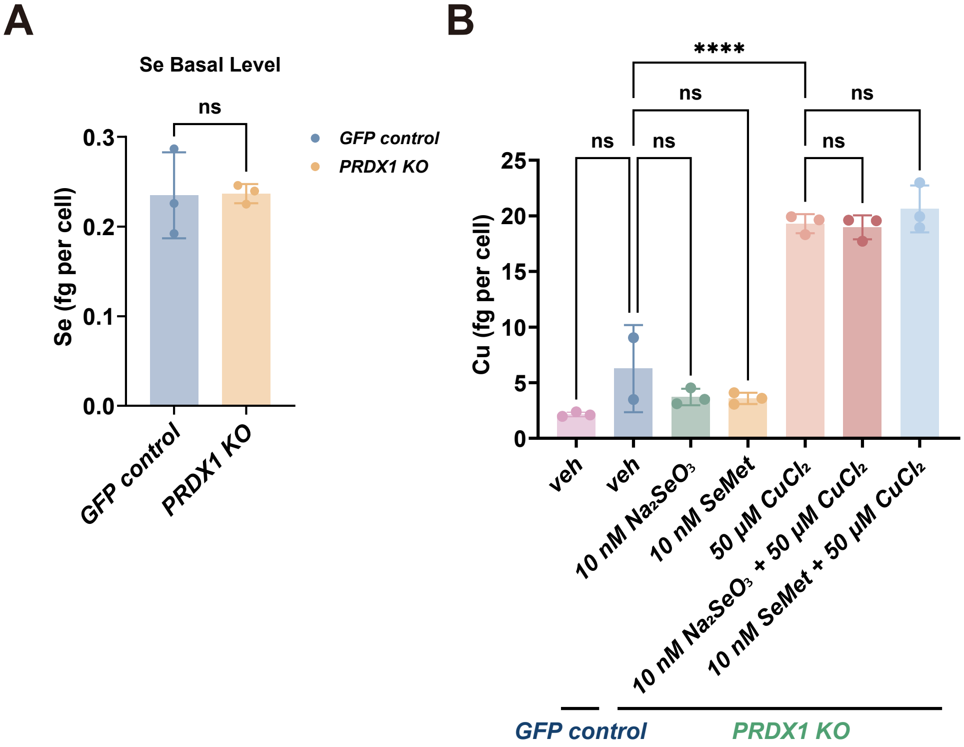

### Supplementary Figure 10

#### Chang et al. Figure S10

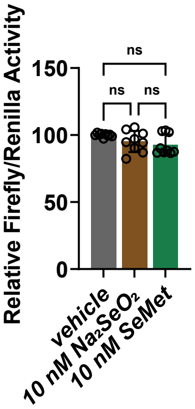

### Supplementary Figure 11

#### Chang et al. Figure S11

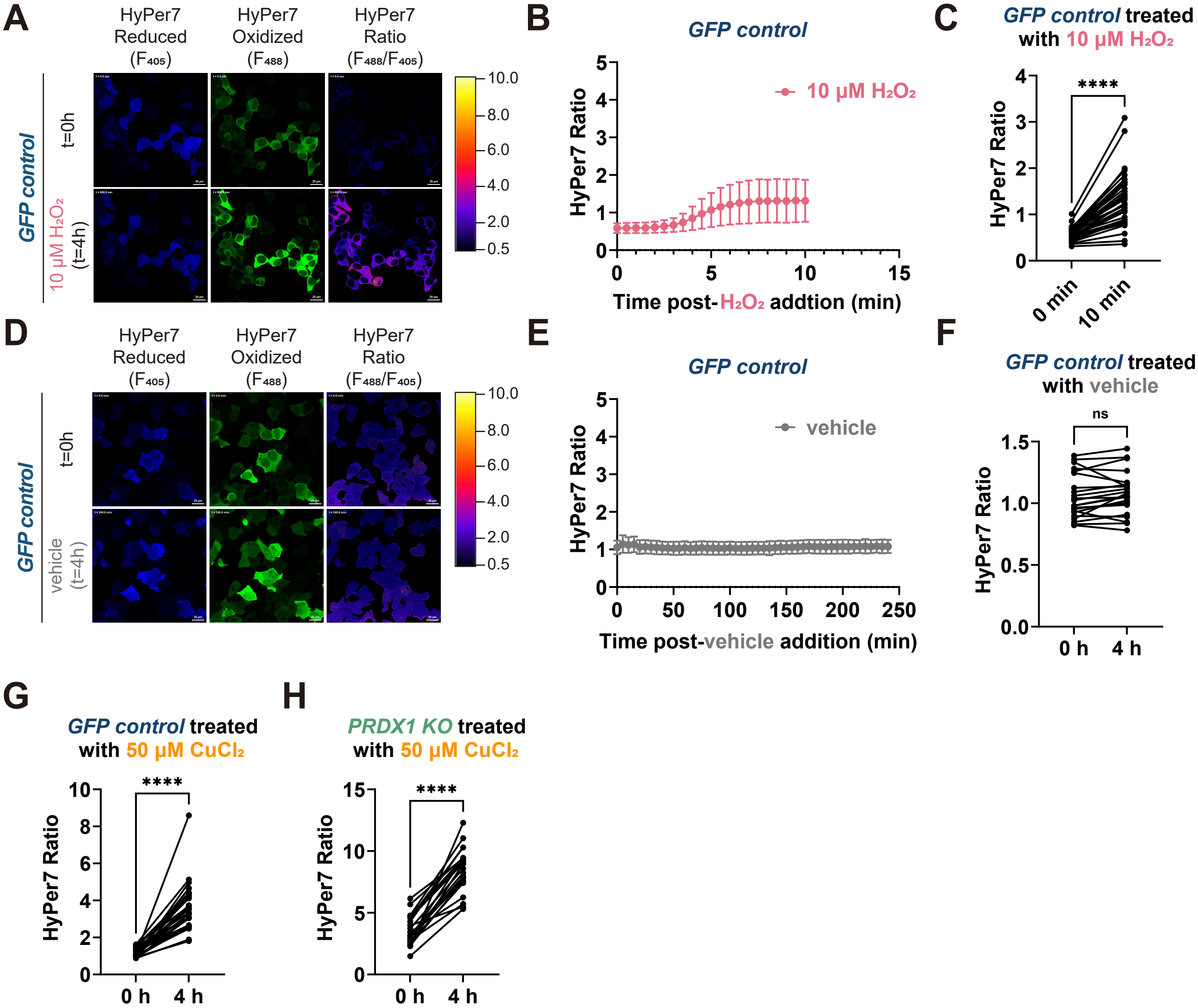

### Supplementary Figure 12

#### Chang et al. Figure S12

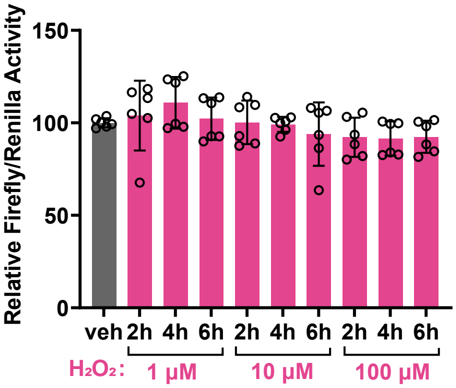
