## Supplementary File 2 for "Peroxiredoxin 1 sustains selenoprotein synthesis to promote cellular resistance to copper stress": Supplementary File 2 GO Reactome R Script.py

```
from pathlib import Path
import numpy as np
import pandas as pd
import matplotlib.pyplot as plt

# 1. Input data: pathway, term size, gene count, adjusted P-value
data = [
    ('TP53 Regulates Metabolic Genes', 30, 5, 4.333e-4),
    ('Transcriptional Regulation by TP53', 37, 5, 6.366e-4),
    ('Regulation of cholesterol biosynthesis by SREBP (SREBF)', 26, 4, 2.148e-3),
    ('Selenoamino acid metabolism', 13, 3, 4.403e-3),
    ('RNA Polymerase II Transcription', 79, 5, 8.619e-3),
    ('Generic Transcription Pathway', 78, 5, 8.619e-3),
    ('Gene expression (Transcription)', 85, 5, 1.039e-2),
    ('Activation of gene expression by SREBF (SREBP)', 23, 3, 1.288e-2),
    ('Respiratory electron transport', 98, 5, 1.488e-2),
    ('Detoxification of Reactive Oxygen Species', 26, 3, 1.488e-2),
]
df = pd.DataFrame(data, columns=['Pathway', 'Term size', 'Gene count', 'Adjusted P'])

# 2. Calculate enrichment
N = 2933  # Effective background size (U)
n = 25    # Query size (Q)
df['Fold enrichment'] = (df['Gene count'] / n) / (df['Term size'] / N)
df['-log10(Padj)'] = -np.log10(df['Adjusted P'])
df = df.sort_values('Fold enrichment', ascending=True)

# 3. Customize plot (compact reference layout)
plt.rcParams.update({'font.family': 'sans-serif', 'font.size': 8,
                     'svg.fonttype': 'none', 'pdf.fonttype': 42})
fig = plt.figure(figsize=(6.3, 3.0))
ax = fig.add_axes([0.49, 0.17, 0.30, 0.76])
size_scale = 30  # Marker area per gene; increase for larger bubbles
cmap = 'RdPu'  # Original pink-purple palette
color_min = 1.0  # Avoid very pale colors at the low end
color_max = 3.4
points = ax.scatter(df['Fold enrichment'], df['Pathway'],
                    s=df['Gene count'] * size_scale,
                    c=df['-log10(Padj)'], cmap=cmap,
                    vmin=color_min, vmax=color_max,
                    edgecolors='none')
ax.set_xlabel('Fold enrichment')
ax.set_xlim(0, 30)
ax.set_xticks([0, 10, 20, 30])
ax.set_ylim(-0.5, len(df)-0.5)
ax.spines[['top', 'right']].set_visible(False)
ax.tick_params(axis='both', length=3, pad=2)

# Stack the colorbar above the gene-count legend, outside the plot
cax = fig.add_axes([0.825, 0.59, 0.026, 0.29])
cbar = fig.colorbar(points, cax=cax, ticks=[1, 2, 3])
cbar.ax.set_title(r'$-\log_{10}(P_{adj})$', fontsize=8, pad=5)
cbar.outline.set_visible(False)
cbar.ax.tick_params(length=2, pad=2)
counts = [2, 4, 6]  # Legend values only; actual data remain unchanged
handles = [ax.scatter([], [], s=k * size_scale, color='black',
                      edgecolors='none', label=str(k)) for k in counts]
ax.legend(handles=handles, title='Gene count', loc='upper left',
          bbox_to_anchor=(0.805, 0.53), bbox_transform=fig.transFigure,
          frameon=False, labelspacing=0.85, borderaxespad=0,
          handletextpad=0.3, title_fontsize=8, fontsize=8)

# 4. Save results beside this script
out = Path(__file__).resolve().parent
for extension in ('png', 'svg', 'pdf'):
    fig.savefig(out / f'reactome_bubble_final.{extension}', dpi=600,
                bbox_inches='tight')
df.to_csv(out / 'reactome_enrichment_calculated.csv', index=False)
plt.show()
```
