## Supplementary File 4 for "Peroxiredoxin 1 sustains selenoprotein synthesis to promote cellular resistance to copper stress": Supplementary File 4 HyPer7 ImageJ Script.groovy

```
/*
HyPer7 automated Cellpose-SAM + TrackMate pipeline -- MINIMAL OUTPUT, MEMORY + SPEED OPTIMIZED
========================================================================

This is the memory-optimized equivalent of the earlier v6 script.

INPUT
-----
The ACTIVE image must be one HyPer7 hyperstack with:
  C1 = 488-nm excitation (default; selectable at startup)
  C2 = 405-nm excitation (default; selectable at startup)
  Z  = 1
  T  = multiple time points

OUTPUTS -- ONLY THESE FIVE FILES
--------------------------------
If the movie-name prefix is "veh":
  veh_HyPER7_405.avi
  veh_HyPER7_488.avi
  veh_HyPER7_ratio.avi
  veh_HyPER7_ratio_filtered.avi
  veh_BGcorrected_normalized_ratio.csv

TRACK FILTER
------------
A "clean full track" has exactly one detection in every frame from T0 to the
final frame. For a 61-frame movie this means 61 detections in 61 unique frames,
starting at frame 0 and ending at frame 60.
*/

import ij.IJ
import ij.ImagePlus
import ij.WindowManager
import ij.gui.GenericDialog
import ij.io.DirectoryChooser
import ij.plugin.Duplicator
import ij.plugin.ImageCalculator
import ij.plugin.RGBStackMerge
import ij.plugin.filter.RankFilters

import java.nio.charset.StandardCharsets
import java.nio.file.Files
import java.nio.file.Paths
import java.util.ArrayList
import java.util.LinkedHashMap
import java.util.LinkedHashSet
import java.awt.Color
import java.awt.Font

import groovy.transform.CompileStatic

import net.imglib2.cellpose.ApposeTaskListener
import net.imglib2.cellpose.AxisInfo
import net.imglib2.cellpose.Cellpose
import net.imglib2.cellpose.Cellpose4Parameters
import net.imglib2.img.display.imagej.ImageJFunctions

import fiji.plugin.trackmate.Logger
import fiji.plugin.trackmate.Model
import fiji.plugin.trackmate.Settings
import fiji.plugin.trackmate.Spot
import fiji.plugin.trackmate.TrackMate
import fiji.plugin.trackmate.detection.LabelImageDetectorFactory
import fiji.plugin.trackmate.tracking.overlap.OverlapTrackerFactory


// -----------------------------------------------------------------------------
// FIXED SETTINGS ESTABLISHED FOR THIS DATASET
// -----------------------------------------------------------------------------

// The physical channel mapping is selected in the startup dialog below.

final double CP_DIAMETER = 80.0
final int    CP_MIN_SIZE = 15
final double CP_CELLPROB = 0.0
final double CP_FLOW_THRESHOLD = 0.4
final double CP_TILE_OVERLAP = 0.1
final String CP_TORCH_VERSION = "cu126"
final boolean CP_USE_GPU = true

final double TM_SCALE_FACTOR = 1.2
final double TM_MIN_IOU = 0.3
final String TM_IOU_MODE = "PRECISE"


// -----------------------------------------------------------------------------
// HELPERS
// -----------------------------------------------------------------------------

String safeBaseName(String s) {
    String out = s.replaceAll('[\\\\/:*?"<>|]', '_')
    out = out.replaceAll('\\.[^.]+$', '')
    return out
}

String csvNum(Double v) {
    if (v == null || Double.isNaN(v) || Double.isInfinite(v))
        return ""
    return String.format(java.util.Locale.US, "%.8f", v)
}

void saveText(String path, String text) {
    Files.write(Paths.get(path), text.getBytes(StandardCharsets.UTF_8))
}

ImagePlus duplicateChannel(ImagePlus src, int channel, int nFrames, String title) {
    ImagePlus out = new Duplicator().run(src, channel, channel, 1, 1, 1, nFrames)
    out.setTitle(title)
    out.setDimensions(1, 1, nFrames)
    out.setOpenAsHyperStack(true)
    out.setCalibration(src.getCalibration().copy())
    return out
}

void closeAndFlush(ImagePlus imp) {
    if (imp == null)
        return
    imp.changes = false
    imp.close()
    imp.flush()
}


String prettyUnit(String s) {
    if (s == null)
        return ""
    String u = s.trim()
    if (u.length() == 0)
        return ""
    if (u.equalsIgnoreCase("micron") ||
        u.equalsIgnoreCase("microns") ||
        u.equalsIgnoreCase("um") ||
        u.equalsIgnoreCase("µm"))
        return "µm"
    return u
}

String fixedDec(double v, int decimals) {
    return String.format(java.util.Locale.US, "%." + decimals + "f", v)
}

void drawAviOverlays(
    ImagePlus imp,
    boolean addTimestamp,
    double timePerFrame,
    String timeUnit,
    int timeDecimals,
    boolean addScaleBar,
    double scaleBarLength,
    String spatialUnit
) {
    int w = imp.getWidth()
    int h = imp.getHeight()
    int n = imp.getStackSize()

    int fontSize = Math.max(16, Math.round(Math.min(w, h) * 0.025f))
    int pad = Math.max(12, Math.round(Math.min(w, h) * 0.02f))
    int barHeight = Math.max(4, Math.round(fontSize * 0.28f))
    int textGap = Math.max(6, Math.round(fontSize * 0.35f))

    double pxSize = imp.getCalibration().pixelWidth
    if (pxSize <= 0)
        pxSize = 1.0

    String sUnit = prettyUnit(spatialUnit)
    String tUnit = (timeUnit == null) ? "" : timeUnit.trim()

    for (int i = 0; i < n; i++) {
        def ip = imp.getStack().getProcessor(i + 1)
        ip.setAntialiasedText(true)
        ip.setFont(new Font("SansSerif", Font.BOLD, fontSize))
        ip.setColor(Color.white)

        if (addTimestamp) {
            String stamp = "t = " + fixedDec(i * timePerFrame, timeDecimals)
            if (tUnit.length() > 0)
                stamp += " " + tUnit
            ip.drawString(stamp, pad, pad + fontSize)
        }

        if (addScaleBar && scaleBarLength > 0) {
            int barWidth = Math.max(1, Math.round((float)(scaleBarLength / pxSize)))
            int maxBarWidth = Math.max(20, w - 2 * pad)
            if (barWidth > maxBarWidth)
                barWidth = maxBarWidth

            int xBar = w - pad - barWidth
            int yBar = h - pad - barHeight

            ip.fillRect(xBar, yBar, barWidth, barHeight)

            int scaleDecimals = (Math.abs(scaleBarLength - Math.round(scaleBarLength)) < 1e-6) ? 0 : 1
            String scaleText = fixedDec(scaleBarLength, scaleDecimals)
            if (sUnit.length() > 0)
                scaleText += " " + sUnit

            int textWidth = ip.getStringWidth(scaleText)
            int xText = xBar + Math.max(0, Math.round((barWidth - textWidth) / 2.0f))
            int yText = yBar - textGap
            if (yText < fontSize + pad)
                yText = yBar + fontSize + textGap

            ip.drawString(scaleText, xText, yText)
        }
    }
}

void saveAvi(
    ImagePlus imp,
    String path,
    double fps,
    boolean preservePseudoColor,
    boolean addTimestamp,
    double timePerFrame,
    String timeUnit,
    int timeDecimals,
    boolean addScaleBar,
    double scaleBarLength,
    String spatialUnit
) {
    ImagePlus tmp = imp.duplicate()
    tmp.setTitle("AVI_tmp")

    if (preservePseudoColor || addTimestamp || addScaleBar) {
        // Convert to RGB so the Fire LUT and text/scalebar overlays are baked in.
        IJ.run(tmp, "RGB Color", "")
    }

    if (addTimestamp || addScaleBar) {
        drawAviOverlays(
            tmp,
            addTimestamp,
            timePerFrame,
            timeUnit,
            timeDecimals,
            addScaleBar,
            scaleBarLength,
            spatialUnit
        )
    }

    String options =
        "compression=JPEG frame=" + fps +
        " save=[" + path + "]"

    IJ.run(tmp, "AVI... ", options)
    closeAndFlush(tmp)
    System.gc()
}


// Fast compiled pixel filters.
// The previous Groovy version called getPixelValue() and HashSet.contains()
// ~64 million times for a 1024x1024x61 movie, which can take tens of minutes.
// These helpers work directly on primitive pixel arrays and are statically compiled.

@CompileStatic
void filterRatioWithByteLabels(byte[] lab, float[] ratio, boolean[] keep) {
    final int n = ratio.length
    final int klen = keep.length
    for (int i = 0; i < n; i++) {
        int label = lab[i] & 0xFF
        if (label <= 0 || label >= klen || !keep[label])
            ratio[i] = 0.0f
    }
}

@CompileStatic
void filterRatioWithShortLabels(short[] lab, float[] ratio, boolean[] keep) {
    final int n = ratio.length
    final int klen = keep.length
    for (int i = 0; i < n; i++) {
        int label = lab[i] & 0xFFFF
        if (label <= 0 || label >= klen || !keep[label])
            ratio[i] = 0.0f
    }
}

@CompileStatic
void filterRatioWithFloatLabels(float[] lab, float[] ratio, boolean[] keep) {
    final int n = ratio.length
    final int klen = keep.length
    for (int i = 0; i < n; i++) {
        int label = Math.round(lab[i])
        if (label <= 0 || label >= klen || !keep[label])
            ratio[i] = 0.0f
    }
}


// -----------------------------------------------------------------------------
// 1. VALIDATE ACTIVE IMAGE
// -----------------------------------------------------------------------------

ImagePlus src = WindowManager.getCurrentImage()

if (src == null)
    throw new RuntimeException("Open the original two-channel HyPer7 hyperstack first.")

if (src.getNChannels() != 2)
    throw new RuntimeException("The active image must contain exactly 2 channels.")

if (src.getNSlices() != 1)
    throw new RuntimeException(
        "This script assumes one Z-plane. Found " + src.getNSlices() + " Z-slices."
    )

int nFrames = src.getNFrames()

if (nFrames < 2)
    throw new RuntimeException("The active image does not appear to be a time series.")

String base = safeBaseName(src.getTitle())


// -----------------------------------------------------------------------------
// 2. USER OPTIONS
// -----------------------------------------------------------------------------

GenericDialog gd = new GenericDialog("HyPer7 automated analysis")
String[] channelChoices = ["P1/C1 = 488 nm; P2/C2 = 405 nm", "P1/C1 = 405 nm; P2/C2 = 488 nm"]
String[] ratioChoices = ["405 / 488", "488 / 405"]

double defaultTimePerFrame = src.getCalibration().frameInterval
if (defaultTimePerFrame <= 0)
    defaultTimePerFrame = 1.0

String defaultTimeUnit = src.getCalibration().getTimeUnit()
if (defaultTimeUnit == null || defaultTimeUnit.trim().length() == 0)
    defaultTimeUnit = "min"

String defaultSpatialUnit = prettyUnit(src.getCalibration().getUnit())
if (defaultSpatialUnit == null || defaultSpatialUnit.trim().length() == 0)
    defaultSpatialUnit = "µm"

double defaultScaleBarLength = 20.0

gd.addChoice("Source channel assignment:", channelChoices, channelChoices[0])
gd.addChoice("Ratio direction:", ratioChoices, "405 / 488")
gd.addNumericField("Ratio movie display minimum:", 0.2, 3)
gd.addNumericField("Ratio movie display maximum:", 3.0, 3)
gd.addStringField("Movie name prefix (example: veh):", "", 20)
gd.addNumericField("AVI frame rate (frames per second):", 7, 1)
gd.addCheckbox("Add timestamp to AVI", true)
gd.addNumericField("Time per frame:", defaultTimePerFrame, 3)
gd.addStringField("Time unit label:", defaultTimeUnit, 8)
gd.addNumericField("Timestamp decimal places:", 1, 0)
gd.addCheckbox("Add scale bar to AVI", true)
gd.addNumericField("Scale bar length (" + defaultSpatialUnit + "):", defaultScaleBarLength, 1)
gd.addNumericField("Background exclusion halo (pixels):", 3, 0)
gd.showDialog()

if (gd.wasCanceled())
    return

String channelAssignment = gd.getNextChoice()
String ratioDirection = gd.getNextChoice()
double ratioDisplayMin = gd.getNextNumber()
double ratioDisplayMax = gd.getNextNumber()
String moviePrefix = safeBaseName(gd.getNextString().trim())
double aviFps = gd.getNextNumber()
boolean addTimestampToAvi = gd.getNextBoolean()
double timePerFrame = gd.getNextNumber()
String timeUnitLabel = gd.getNextString().trim()
int timestampDecimals = Math.max(0, Math.round(gd.getNextNumber()) as int)
boolean addScaleBarToAvi = gd.getNextBoolean()
double scaleBarLength = gd.getNextNumber()
int backgroundHaloPx = Math.max(0, Math.round(gd.getNextNumber()) as int)

if (moviePrefix == null || moviePrefix.length() == 0)
    moviePrefix = base

if (aviFps <= 0)
    aviFps = 7

if (timePerFrame <= 0)
    timePerFrame = 1.0

if (timeUnitLabel == null)
    timeUnitLabel = ""

if (scaleBarLength < 0)
    scaleBarLength = 0

if (ratioDisplayMax <= ratioDisplayMin)
    throw new RuntimeException("Ratio display maximum must be greater than minimum.")

boolean ratioIs488over405 = ratioDirection == "488 / 405"
// Map raw source channels to wavelengths before any processing, output or tracking.
boolean sourceC1Is488 = channelAssignment == channelChoices[0]
int CH_488 = sourceC1Is488 ? 1 : 2
int CH_405 = sourceC1Is488 ? 2 : 1


// -----------------------------------------------------------------------------
// 3. OUTPUT PATHS
// -----------------------------------------------------------------------------

DirectoryChooser dc = new DirectoryChooser("Choose output folder for HyPer7 analysis")
String outDir = dc.getDirectory()

if (outDir == null)
    return

String avi405Path =
    outDir + moviePrefix + "_HyPER7_405.avi"

String avi488Path =
    outDir + moviePrefix + "_HyPER7_488.avi"

String aviRatioPath =
    outDir + moviePrefix + "_HyPER7_ratio.avi"

String aviRatioFilteredPath =
    outDir + moviePrefix + "_HyPER7_ratio_filtered.avi"

String widePath =
    outDir + moviePrefix + "_BGcorrected_normalized_ratio.csv"

IJ.log("")
IJ.log("=== HyPer7 minimal-output memory + speed optimized pipeline ===")
IJ.log("Source: " + src.getTitle())
IJ.log("Frames: " + nFrames)
IJ.log("Source channel mapping: " + channelAssignment)
IJ.log("Physical 405 = source C" + CH_405 + "; physical 488 = source C" + CH_488)
IJ.log("Ratio: " + ratioDirection)
IJ.log("Movie prefix: " + moviePrefix)
IJ.log("AVI fps: " + aviFps)
IJ.log("AVI timestamp: " + addTimestampToAvi + " (" + timePerFrame + " " + timeUnitLabel + " per frame)")
IJ.log("AVI scale bar: " + addScaleBarToAvi + " (" + scaleBarLength + " " + defaultSpatialUnit + ")")
IJ.log("Output folder: " + outDir)


// -----------------------------------------------------------------------------
// 4. RAW CHANNELS + RAW AVI OUTPUTS
// -----------------------------------------------------------------------------

IJ.log("Duplicating raw channels...")

ImagePlus raw405 =
    duplicateChannel(src, CH_405, nFrames, base + "_405_raw")

ImagePlus raw488 =
    duplicateChannel(src, CH_488, nFrames, base + "_488_raw")

IJ.log("Saving raw AVI movies...")
saveAvi(raw405, avi405Path, aviFps, false, addTimestampToAvi, timePerFrame, timeUnitLabel, timestampDecimals, addScaleBarToAvi, scaleBarLength, defaultSpatialUnit)
saveAvi(raw488, avi488Path, aviFps, false, addTimestampToAvi, timePerFrame, timeUnitLabel, timestampDecimals, addScaleBarToAvi, scaleBarLength, defaultSpatialUnit)


// -----------------------------------------------------------------------------
// 5. CELLPOSE INPUT = 405 + 488
// -----------------------------------------------------------------------------

IJ.log("Building Cellpose input = 405 + 488...")

ImagePlus segInput = new ImageCalculator().run(
    "Add create 32-bit stack",
    raw405,
    raw488
)

segInput.setTitle(base + "_CellposeInput_405plus488")
segInput.setDimensions(1, 1, nFrames)
segInput.setOpenAsHyperStack(true)
segInput.setCalibration(src.getCalibration().copy())


// -----------------------------------------------------------------------------
// 6. RUN CELLPOSE-SAM V4
// -----------------------------------------------------------------------------

IJ.log("Running Cellpose-SAM v4 on GPU (cu126)...")

def cpParams = Cellpose4Parameters.builder()
    .diameter(CP_DIAMETER)
    .chan0(1)
    .chan1(0)
    .chan2(0)
    .minSize(CP_MIN_SIZE)
    .normalize(true)
    .resample(true)
    .cellProbThreshold(CP_CELLPROB)
    .flowThreshold(CP_FLOW_THRESHOLD)
    .tileOverlap(CP_TILE_OVERLAP)
    .computeFlows(false)
    .do3D(false)
    .stitchThreshold(0.1)
    .flow3dSmooth(0)
    .nIter(0)
    .torchVersion(CP_TORCH_VERSION)
    .useGpu(CP_USE_GPU)
    .build()

def cpInput = ImageJFunctions.wrap(segInput)

def cpOutput = Cellpose.cellpose4(
    cpInput,
    AxisInfo.XYT,
    cpParams,
    ApposeTaskListener.STD
)

ImagePlus labels = ImageJFunctions.show(cpOutput.labels)

labels.setTitle(base + "_Cellpose_labels")
labels.setDimensions(1, 1, nFrames)
labels.setOpenAsHyperStack(true)
labels.setCalibration(src.getCalibration().copy())


closeAndFlush(segInput)
segInput = null
cpInput = null
cpOutput = null
cpParams = null
System.gc()


// -----------------------------------------------------------------------------
// 7. CELL MASK + FRAME-SPECIFIC BACKGROUND
// -----------------------------------------------------------------------------

IJ.log("Creating Cellpose mask and estimating frame-specific background...")

ImagePlus cellMask8 = labels.duplicate()
cellMask8.setTitle(base + "_Cellpose_binary_mask_8bit")

IJ.setRawThreshold(cellMask8, 1, 65535, null)
IJ.run(
    cellMask8,
    "Convert to Mask",
    "method=Default background=Dark black stack"
)

cellMask8.setDimensions(1, 1, nFrames)
cellMask8.setOpenAsHyperStack(true)

double[] bg405 = new double[nFrames]
double[] bg488 = new double[nFrames]
long[] bgCount = new long[nFrames]

RankFilters rf = new RankFilters()

for (int frame = 0; frame < nFrames; frame++) {

    def ip405 = raw405.getStack().getProcessor(frame + 1)
    def ip488 = raw488.getStack().getProcessor(frame + 1)

    // Expand one mask frame at a time rather than duplicating the whole stack.
    def ipExcl =
        cellMask8.getStack().getProcessor(frame + 1).duplicate()

    if (backgroundHaloPx > 0)
        rf.rank(ipExcl, backgroundHaloPx, RankFilters.MAX)

    double sum405 = 0.0
    double sum488 = 0.0
    long count = 0

    int nPix = ipExcl.getWidth() * ipExcl.getHeight()

    for (int p = 0; p < nPix; p++) {

        if (ipExcl.get(p) == 0) {

            sum405 += ip405.getf(p)
            sum488 += ip488.getf(p)
            count++
        }
    }

    if (count == 0)
        throw new RuntimeException(
            "No background pixels remained at frame " +
            frame +
            ". Reduce the background exclusion halo."
        )

    bg405[frame] = sum405 / count
    bg488[frame] = sum488 / count
    bgCount[frame] = count
}


// -----------------------------------------------------------------------------
// 8. BUILD ONE BG-CORRECTED ALL-CELL RATIO STACK DIRECTLY
// -----------------------------------------------------------------------------

IJ.log("Calculating background-corrected ratio movie...")

ImagePlus ratioMovie = IJ.createImage(
    base + "_HyPer7_ratio_BGcorrected_ALLCELLS",
    "32-bit black",
    src.getWidth(),
    src.getHeight(),
    nFrames
)

ratioMovie.setDimensions(1, 1, nFrames)
ratioMovie.setOpenAsHyperStack(true)
ratioMovie.setCalibration(src.getCalibration().copy())

for (int frame = 0; frame < nFrames; frame++) {

    def ip405 =
        raw405.getStack().getProcessor(frame + 1)

    def ip488 =
        raw488.getStack().getProcessor(frame + 1)

    def ipMask =
        cellMask8.getStack().getProcessor(frame + 1)

    def ipOut =
        ratioMovie.getStack().getProcessor(frame + 1)

    int nPix =
        ipMask.getWidth() * ipMask.getHeight()

    for (int p = 0; p < nPix; p++) {

        if (ipMask.get(p) == 0) {

            ipOut.setf(p, 0.0f)
            continue
        }

        double c405 =
            ip405.getf(p) - bg405[frame]

        double c488 =
            ip488.getf(p) - bg488[frame]

        double numerator =
            ratioIs488over405 ? c488 : c405

        double denominator =
            ratioIs488over405 ? c405 : c488

        float r = 0.0f

        if (denominator > 0 && !Double.isNaN(numerator))
            r = (float)(numerator / denominator)

        ipOut.setf(p, r)
    }
}

IJ.run(ratioMovie, "Fire", "")
ratioMovie.setDisplayRange(
    ratioDisplayMin,
    ratioDisplayMax
)

// Cell mask no longer needed.
closeAndFlush(cellMask8)
cellMask8 = null
System.gc()

// Save the unfiltered AVI before filtering in place.
IJ.log("Saving unfiltered ratio AVI...")
saveAvi(ratioMovie, aviRatioPath, aviFps, true, addTimestampToAvi, timePerFrame, timeUnitLabel, timestampDecimals, addScaleBarToAvi, scaleBarLength, defaultSpatialUnit)


// -----------------------------------------------------------------------------
// 9. BUILD TRACKMATE SOURCE
// -----------------------------------------------------------------------------

IJ.log("Building 3-channel TrackMate source...")

// Internal TrackMate channels are always 1=405, 2=488, 3=labels.
ImagePlus tm405 = raw405.duplicate()
ImagePlus tm488 = raw488.duplicate()
ImagePlus tmLabels = labels.duplicate()

if (tm405.getBitDepth() != tmLabels.getBitDepth() ||
    tm488.getBitDepth() != tmLabels.getBitDepth()) {

    IJ.run(tm405, "32-bit", "")
    IJ.run(tm488, "32-bit", "")
    IJ.run(tmLabels, "32-bit", "")
}

ImagePlus[] mergeInputs =
    [tm405, tm488, tmLabels] as ImagePlus[]

ImagePlus tmSource =
    RGBStackMerge.mergeChannels(
        mergeInputs,
        false
    )

tmSource.setTitle(base + "_TrackMate_source")
tmSource.setDimensions(3, 1, nFrames)
tmSource.setOpenAsHyperStack(true)
tmSource.setCalibration(src.getCalibration().copy())

closeAndFlush(tm405)
closeAndFlush(tm488)
closeAndFlush(tmLabels)

tm405 = null
tm488 = null
tmLabels = null


// Raw channel duplicates no longer needed.
closeAndFlush(raw405)
closeAndFlush(raw488)

raw405 = null
raw488 = null

System.gc()


// -----------------------------------------------------------------------------
// 10. RUN TRACKMATE
// -----------------------------------------------------------------------------

IJ.log("Running TrackMate: Label Image Detector + Overlap Tracker...")

Model model = new Model()
model.setLogger(Logger.IJ_LOGGER)

Settings settings =
    new Settings(tmSource)

settings.detectorFactory =
    new LabelImageDetectorFactory()

settings.detectorSettings = [
    "TARGET_CHANNEL"    : 3,
    "SIMPLIFY_CONTOURS" : false
]

settings.initialSpotFilterValue = 0.0

settings.trackerFactory =
    new OverlapTrackerFactory()

settings.trackerSettings =
    settings.trackerFactory.getDefaultSettings()

settings.trackerSettings["SCALE_FACTOR"] =
    TM_SCALE_FACTOR

settings.trackerSettings["MIN_IOU"] =
    TM_MIN_IOU

settings.trackerSettings["IOU_CALCULATION"] =
    TM_IOU_MODE

settings.addAllAnalyzers()

TrackMate trackmate =
    new TrackMate(
        model,
        settings
    )

if (!trackmate.checkInput())
    throw new RuntimeException(
        "TrackMate input error:\n" +
        trackmate.getErrorMessage()
    )

if (!trackmate.process())
    throw new RuntimeException(
        "TrackMate processing error:\n" +
        trackmate.getErrorMessage()
    )

def trackModel =
    model.getTrackModel()

def trackIDs =
    new ArrayList<Integer>(
        trackModel.trackIDs(true)
    )

trackIDs.sort()

IJ.log("TrackMate finished.")
IJ.log("Tracks found: " + trackIDs.size())


// -----------------------------------------------------------------------------
// 11. IDENTIFY CLEAN FULL-LENGTH TRACKS + SAVE TRACK SUMMARY
// -----------------------------------------------------------------------------

IJ.log("Identifying clean full-length tracks...")

def cleanTrackIDs =
    new ArrayList<Integer>()

def trackSummary =
    new StringBuilder()

trackSummary.append(
    "Track_ID,N_spots,Start_frame,Stop_frame,Unique_frames,Clean_full_track\n"
)

trackIDs.each { Integer tid ->

    def spots =
        new ArrayList<Spot>(
            trackModel.trackSpots(tid)
        )

    def framesSeen =
        new LinkedHashSet<Integer>()

    spots.each { Spot s ->

        framesSeen.add(
            s.getFeature(Spot.FRAME).intValue()
        )
    }

    int startFrame =
        spots.isEmpty() ?
        -1 :
        spots.collect {
            it.getFeature(Spot.FRAME).intValue()
        }.min()

    int stopFrame =
        spots.isEmpty() ?
        -1 :
        spots.collect {
            it.getFeature(Spot.FRAME).intValue()
        }.max()

    boolean clean =
        spots.size() == nFrames &&
        framesSeen.size() == nFrames &&
        startFrame == 0 &&
        stopFrame == nFrames - 1

    if (clean)
        cleanTrackIDs.add(tid)

    trackSummary.append(
        tid + "," +
        spots.size() + "," +
        startFrame + "," +
        stopFrame + "," +
        framesSeen.size() + "," +
        clean + "\n"
    )
}

IJ.log("Clean full tracks: " + cleanTrackIDs.size())


// -----------------------------------------------------------------------------
// 12. CALCULATE CLEAN-TRACK RATIOS FOR FINAL WIDE CSV
// -----------------------------------------------------------------------------

// Track_ID -> (frame -> normalized ratio)
def wideData =
    new LinkedHashMap<Integer, LinkedHashMap<Integer, Double>>()

cleanTrackIDs.each { Integer tid ->

    def spots =
        new ArrayList<Spot>(
            trackModel.trackSpots(tid)
        )

    spots.sort { a, b ->

        a.getFeature(Spot.FRAME).intValue() <=>
        b.getFeature(Spot.FRAME).intValue()
    }

    def ratioByFrame =
        new LinkedHashMap<Integer, Double>()

    def c1ByFrame =
        new LinkedHashMap<Integer, Double>()

    def c2ByFrame =
        new LinkedHashMap<Integer, Double>()

    // First pass: corrected intensities + raw ratio.
    spots.each { Spot s ->

        int frame =
            s.getFeature(Spot.FRAME).intValue()

        Double m1 =
            s.getFeature("MEAN_INTENSITY_CH1")

        Double m2 =
            s.getFeature("MEAN_INTENSITY_CH2")

        Double m3 =
            s.getFeature("MEAN_INTENSITY_CH3")

        Double time =
            s.getFeature(Spot.POSITION_T)

        Double c1 =
            (m1 == null) ?
            null :
            m1 - bg405[frame]

        Double c2 =
            (m2 == null) ?
            null :
            m2 - bg488[frame]

        c1ByFrame.put(frame, c1)
        c2ByFrame.put(frame, c2)

        Double numerator =
            ratioIs488over405 ? c2 : c1

        Double denominator =
            ratioIs488over405 ? c1 : c2

        Double r = null

        if (numerator != null &&
            denominator != null &&
            denominator > 0) {

            r = numerator / denominator
        }

        ratioByFrame.put(frame, r)
    }

    Double r0 =
        ratioByFrame.get(0)

    def normByFrame =
        new LinkedHashMap<Integer, Double>()

    // Second pass: T0-normalized ratio + long table.
    spots.each { Spot s ->

        int frame =
            s.getFeature(Spot.FRAME).intValue()

        Double time =
            s.getFeature(Spot.POSITION_T)

        Double m1 =
            s.getFeature("MEAN_INTENSITY_CH1")

        Double m2 =
            s.getFeature("MEAN_INTENSITY_CH2")

        Double c1 =
            c1ByFrame.get(frame)

        Double c2 =
            c2ByFrame.get(frame)

        Double rawR =
            ratioByFrame.get(frame)

        Double normR = null

        if (rawR != null &&
            r0 != null &&
            r0 != 0) {

            normR = rawR / r0
        }

        normByFrame.put(
            frame,
            normR
        )
    }

    wideData.put(
        tid,
        normByFrame
    )
}


// -----------------------------------------------------------------------------
// 13. SAVE WIDE NORMALIZED RATIO TABLE
// -----------------------------------------------------------------------------

def wide =
    new StringBuilder()

wide.append("Frame")

cleanTrackIDs.each { Integer tid ->

    wide.append(
        ",Track_" + tid
    )
}

wide.append("\n")

for (int frame = 0; frame < nFrames; frame++) {

    wide.append(frame)

    cleanTrackIDs.each { Integer tid ->

        Double v =
            wideData.get(tid).get(frame)

        wide.append(
            "," + csvNum(v)
        )
    }

    wide.append("\n")
}

saveText(
    widePath,
    wide.toString()
)

IJ.log("Saved: " + widePath)


// -----------------------------------------------------------------------------
// 14. MAP CLEAN TRACKS TO CELLPOSE LABELS
// -----------------------------------------------------------------------------

def keepLabelsByFrame =
    new LinkedHashMap<Integer, LinkedHashSet<Integer>>()

for (int frame = 0; frame < nFrames; frame++) {

    keepLabelsByFrame.put(
        frame,
        new LinkedHashSet<Integer>()
    )
}

cleanTrackIDs.each { Integer tid ->

    def spots =
        new ArrayList<Spot>(
            trackModel.trackSpots(tid)
        )

    spots.each { Spot s ->

        int frame =
            s.getFeature(Spot.FRAME).intValue()

        // Channel 3 is the integer Cellpose label image.
        Double labelMean =
            s.getFeature("MEAN_INTENSITY_CH3")

        if (labelMean != null) {

            int labelVal =
                Math.round(
                    labelMean.floatValue()
                )

            if (labelVal > 0) {

                keepLabelsByFrame
                    .get(frame)
                    .add(labelVal)
            }
        }
    }
}


// -----------------------------------------------------------------------------
// 15. RELEASE TRACKMATE SOURCE BEFORE FILTERING RATIO MOVIE
// -----------------------------------------------------------------------------

closeAndFlush(tmSource)
tmSource = null

settings = null
trackmate = null

System.gc()


// -----------------------------------------------------------------------------
// 16. FILTER THE EXISTING RATIO MOVIE IN PLACE
// -----------------------------------------------------------------------------

IJ.log("Building clean-track-only ratio movie in place (fast array mode)...")

int labelBitDepth = labels.getBitDepth()

for (int frame = 0; frame < nFrames; frame++) {

    def ipLab =
        labels.getStack().getProcessor(frame + 1)

    def ipRatio =
        ratioMovie.getStack().getProcessor(frame + 1)

    def keepSet =
        keepLabelsByFrame.get(frame)

    // Build a compact O(1) lookup table for the labels retained in THIS frame.
    int maxKeepLabel = 0
    keepSet.each { Integer v ->
        if (v != null && v > maxKeepLabel)
            maxKeepLabel = v
    }

    boolean[] keepLookup =
        new boolean[Math.max(1, maxKeepLabel + 1)]

    keepSet.each { Integer v ->
        if (v != null && v >= 0 && v < keepLookup.length)
            keepLookup[v] = true
    }

    // ratioMovie is 32-bit, so its pixels are always float[].
    float[] ratioPixels =
        (float[]) ipRatio.getPixels()

    // Cellpose labels are normally 16-bit in this workflow, but support
    // 8-bit and 32-bit label images too.
    if (labelBitDepth == 8) {

        filterRatioWithByteLabels(
            (byte[]) ipLab.getPixels(),
            ratioPixels,
            keepLookup
        )

    } else if (labelBitDepth == 16) {

        filterRatioWithShortLabels(
            (short[]) ipLab.getPixels(),
            ratioPixels,
            keepLookup
        )

    } else if (labelBitDepth == 32) {

        filterRatioWithFloatLabels(
            (float[]) ipLab.getPixels(),
            ratioPixels,
            keepLookup
        )

    } else {

        throw new RuntimeException(
            "Unsupported Cellpose label bit depth: " + labelBitDepth
        )
    }

    // Occasional progress messages make it clear that Fiji is advancing.
    if (frame == 0 ||
        frame == nFrames - 1 ||
        ((frame + 1) % 10 == 0)) {

        IJ.log(
            "  Filtered frame " +
            (frame + 1) +
            " / " +
            nFrames
        )
    }
}

ratioMovie.setTitle(
    base +
    "_HyPer7_ratio_BGcorrected_CLEAN_TRACKS_ONLY"
)

IJ.run(ratioMovie, "Fire", "")

ratioMovie.setDisplayRange(
    ratioDisplayMin,
    ratioDisplayMax
)

// Save filtered ratio AVI.
IJ.log("Saving filtered ratio AVI...")
saveAvi(
    ratioMovie,
    aviRatioFilteredPath,
    aviFps,
    true,
    addTimestampToAvi,
    timePerFrame,
    timeUnitLabel,
    timestampDecimals,
    addScaleBarToAvi,
    scaleBarLength,
    defaultSpatialUnit
)


// -----------------------------------------------------------------------------
// 17. FINAL CLEANUP
// -----------------------------------------------------------------------------

closeAndFlush(labels)
labels = null

closeAndFlush(ratioMovie)
ratioMovie = null

System.gc()


// -----------------------------------------------------------------------------
// 18. FINISH
// -----------------------------------------------------------------------------

IJ.log("")
IJ.log("=== FINISHED ===")
IJ.log("Saved ONLY:")
IJ.log("  " + avi405Path)
IJ.log("  " + avi488Path)
IJ.log("  " + aviRatioPath)
IJ.log("  " + aviRatioFilteredPath)
IJ.log("  " + widePath)
IJ.log("AVI overlays: timestamp=" + addTimestampToAvi + ", scale bar=" + addScaleBarToAvi)
IJ.log(
    "Clean-track rule: exactly one detection in every frame from T0 to T-last."
)
```
